# When does cross-method agreement constitute validation? A geometric and mass-conservation analysis

**DOI:** 10.64898/2026.12.12.773586

**Authors:** Jiangbo Xie, Zhongyuan Wang, Yan Li

## Abstract

Hydraulic vulnerability curves constructed by different methods often report similar *ψ*_50_ values, which is commonly interpreted as cross-method validation. We show that this pattern can instead arise geometrically: opposite-sign biases with the required endpoint ordering guarantee an intersection, while a near-midpoint intersection additionally requires suitably balanced bias magnitudes.

We tested this hypothesis with a meta-analysis of 68 method-pair comparisons and bias-function modelling, predicting greater divergence in curve shape (*ψ*_12_, *ψ*_88_, slope) than at *ψ*_50_.

Median method divergence at *ψ*_50_ (0.54 MPa) was smaller than at *ψ*_12_ (0.62 MPa) and *ψ*_88_ (0.72 MPa). Apparent slope differed between methods in 96.30% of records, including those with non-significant *ψ*_50_ divergence, and the direction of optical vulnerability bias varied with wood anatomy, precluding universal correction.

We therefore propose a same-region water-mass-balance screen, implemented here for OV: during net dehydration after embolism initiation, an embolism index such as PEP should increase with cumulative water loss and, where feasible, couple with gas exchange. A zero or negative slope is diagnostic rather than automatically fatal; control-volume fluxes, refilling, plateau placement and detection sensitivity must first be constrained. The screen complements, rather than replaces, *in vivo* optical validation, shifting the criterion from cross-method agreement to water-mass-balance consistency.

## 1. Introduction

As climate change intensifies the frequency and severity of drought events, xylem embolism-induced hydraulic failure has become a key trait for predicting forest decline and vegetation–climate feedbacks (McDowell *et al*., 2008; Choat *et al*., 2012; Cardoso *et al*., 2019; Carminati *et al*., 2026; Larter *et al*., 2026). Vulnerability curves—quantifying the decline in xylem water transport capacity as water potential decreases (Sperry, 1986; Sperry & Tyree, 1988)—are therefore among the most consequential measurements in plant ecophysiology over the past four decades (Brodersen *et al*., 2013; Choat *et al*., 2015; Brodribb *et al*., 2016; Choat *et al*., 2016; Pereira *et al*., 2016; Stewart *et al*., 2025). Yet an increasingly acute methodological crisis is shaking the foundation of this trait: the diverse techniques used to construct vulnerability curves may be measuring fundamentally different biological realities (Table 1; Cochard *et al*., 2013; Venturas *et al*., 2019; Chen *et al*., 2021; Petruzzellis *et al*., 2023; Savi, 2023; Arens *et al*., 2026; De Boeck & Steppe, 2026).

**Table 1.**
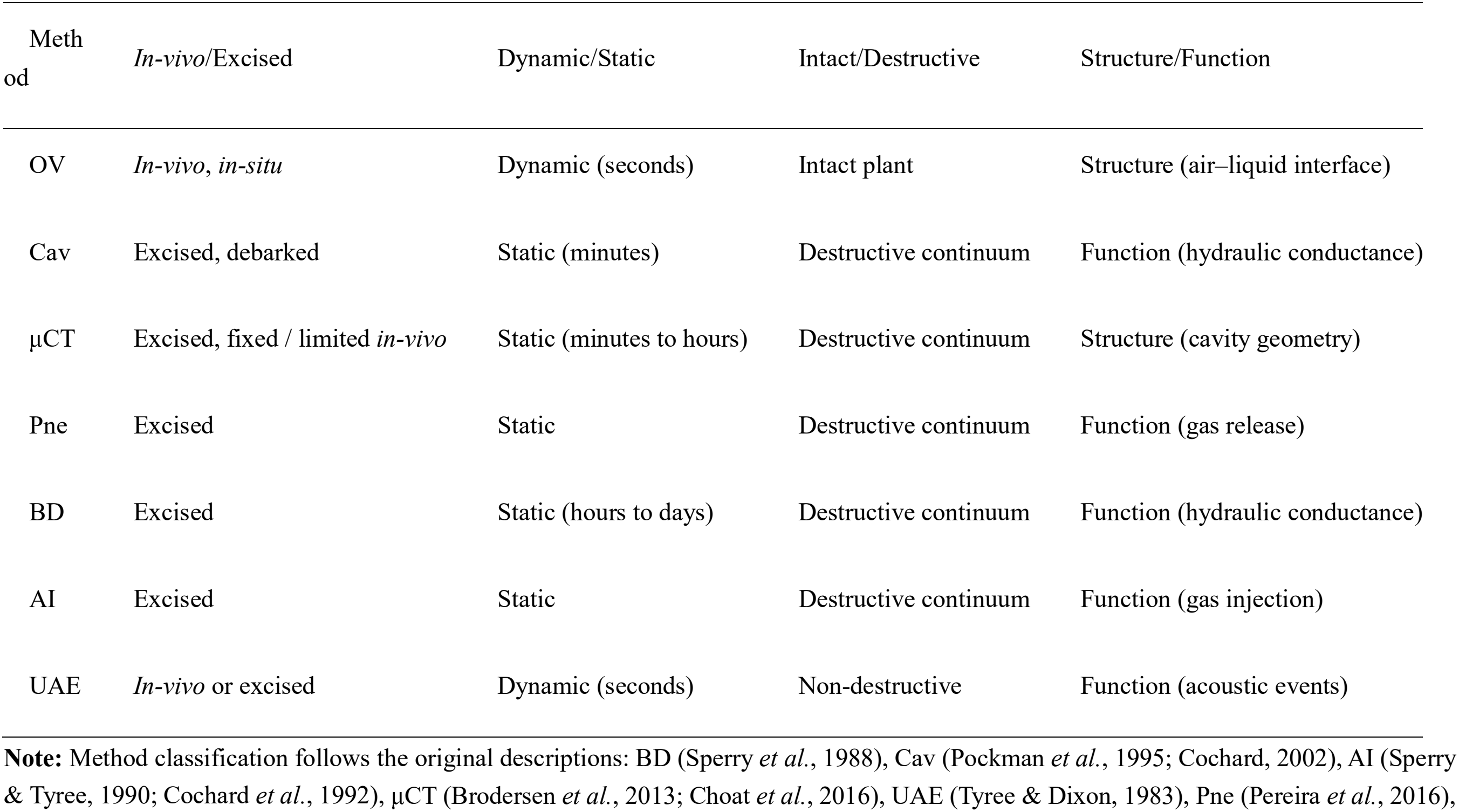
Seven methods positioned in the four-dimensional boundary-condition matrix.

Seven representative method families cover the current methodological landscape (Table 1); other approaches are variants or refinements of these: bench-top dehydration (BD; Sperry *et al*., 1988), centrifugation (centrifuge in Pockman *et al*., 1995; cavitron in Cochard, 2002), air injection (AI; Sperry & Tyree, 1990; Cochard *et al*., 1992), micro-computed tomography (μCT; Brodersen *et al*., 2013; Choat *et al*., 2016), ultrasonic acoustic emission (UAE; Tyree & Dixon, 1983), pneumatic methods (Pne; Pereira *et al*., 2016; Pereira *et al*., 2020) and optical vulnerability (OV; Brodribb *et al*., 2016; Brodribb *et al*., 2017). The leaf OV method, introduced by Brodribb *et al*. (2016), uses transmitted light imaging to detect the spatiotemporal patterns of embolism formation in leaf veins of intact, transpiring plants, offering fine temporal resolution and physiological realism (Table 1). OV has since been used to infer embolism timing relative to stomatal closure (Brodribb *et al*., 2016; Hochberg *et al*., 2017; Cardoso *et al*., 2022), to track reversible turgor and refilling (Brodribb *et al*., 2021), and to characterize whole-plant stomatal responses (Bourbia *et al*., 2023). These studies established OV as an *in vivo*, physiologically realistic method and treated cross-method agreement in *ψ*_50_, or physiological context, as validation. Here we do not propose a new OV method: we ask whether that validation logic is sufficient, and whether the OV signal is internally consistent with water-mass balance and gas exchange in the same region. At the opposite extreme, cavitron (Cav; Cochard *et al*., 2013; Feng *et al*., 2023) measures hydraulic conductance of excised, debarked stem segments under artificial centrifugal force, entirely divorced from the root–soil hydraulic continuum (Table 1). Over the past decade, a large body of work has pursued “method comparisons”—constructing vulnerability curves for the same species with two or more techniques to test whether they converge on a single true value (Brodribb *et al*., 2016; Pereira *et al*., 2016; Brodribb *et al*., 2017; Pratt *et al*., 2020; Guan *et al*., 2021; Feng *et al*., 2023; Peters & Choat, 2025).

The resulting picture is paradoxical: across the method-comparison literature, a recurrent pattern emerges—different methods show striking “agreement” at *ψ*_50_, yet systematic differences persist and remain highly significant at the early (*ψ*_12_) and late (*ψ*_88_) segments, in slope, and in overall curve morphology (Brodersen *et al*., 2013; Torres-Ruiz *et al*., 2014; Venturas *et al*., 2019; Gauthey *et al*., 2020; Sergent *et al*., 2020; Feng *et al*., 2023; Savi, 2023). This “agreement in the middle, divergence at the ends” pattern has long been interpreted as “technical artifacts”—correctable biases in certain methods—while *ψ*_50_ convergence is taken as proof that all methods approximate the same underlying biological truth (Cochard *et al*., 2013; Savi, 2023).

Cochard *et al*. (2013) acknowledged that cross-technique studies yield “contradictory conclusions” and that method-specific biases are “strongly dependent on… anatomy”. Their synthesis preserved BD as the implicit “reference method”, yet the same designation has since been variously assigned to μCT (Cochard *et al*., 2015), large-rotor Cav (Burlett *et al*., 2022), and BD itself (De Baerdemaeker *et al*., 2019), demonstrating that no method has achieved uncontested anchor status (Savi, 2023).

The geometric argument developed here (Notes S1) extends the critical synthesis of Cochard *et al*. (2013) and later cross-method assessments (e.g., Savi, 2023; Peters & Choat, 2025) by explaining why numerical agreement alone cannot establish a reference method. Where method-specific biases produce opposite endpoint orderings, their curves intersect; a near-midpoint crossing further requires appropriate relative magnitudes (Fig. 1). We illustrate this conditional mechanism with OV and Cav, consider uncertainty in *ψ*_50_ comparisons without treating confidence-interval overlap as proof of equivalence, and derive a directional prediction for algorithmic decompression.

**Fig. 1.**
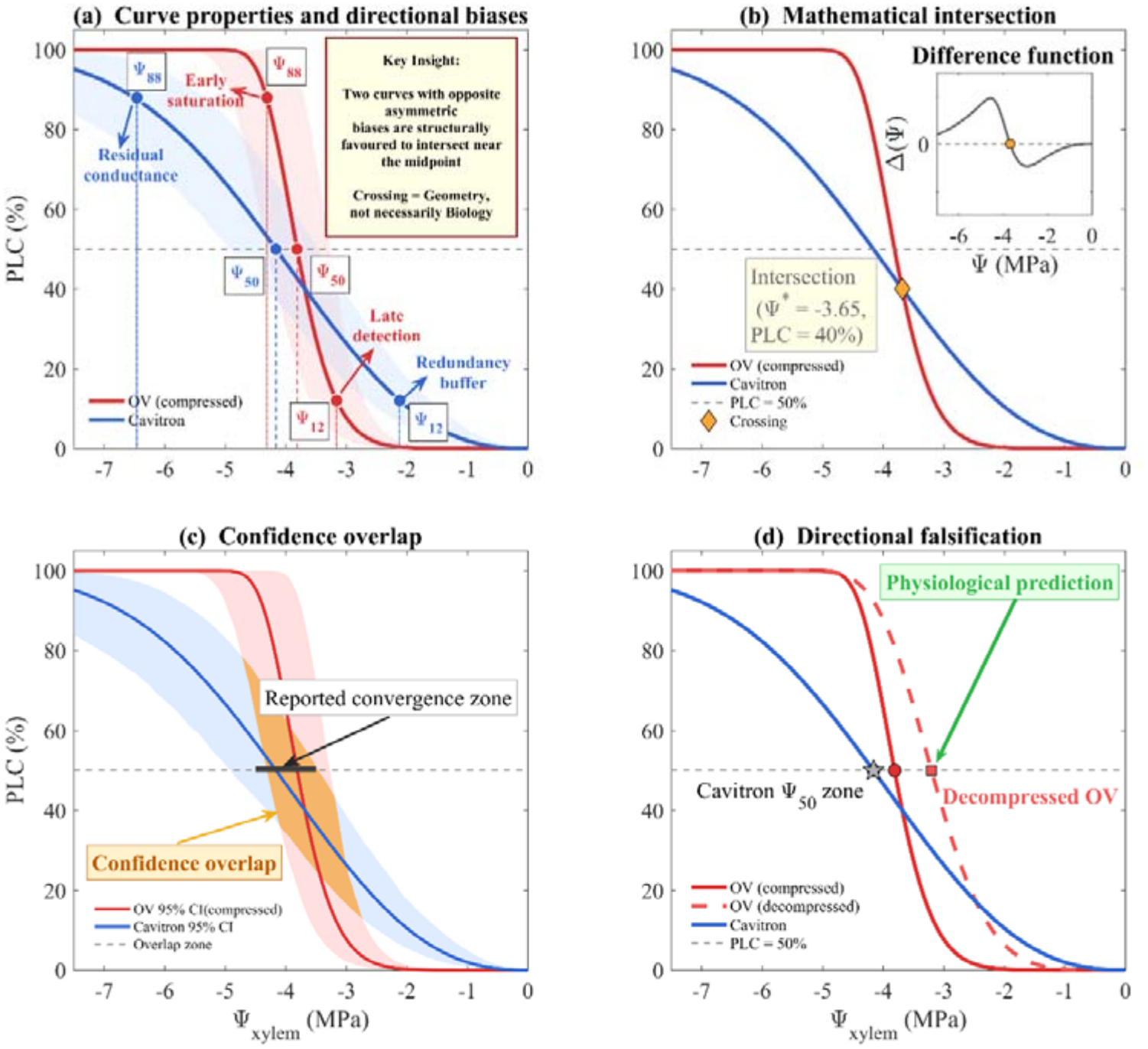
Deconstructing apparent *ψ*_50_ convergence in plant hydraulics. Conceptual illustration of why *ψ*_50_ agreement between the OV and Cav methods (representative extreme pair; the same conditional argument applies to other method pairs satisfying the stated assumptions, Tables 1 and 2) can arise from method-specific bias functions rather than biological validation. (a) Curve properties and directional biases. Vulnerability curves are parameterized with *Pinus halepensis* stem data reported by Feng et al. (2023) as an illustrative example; the parameters are not claimed to be universal. Shape parameters (*c*_*OV*_ = 9.0, *c*_*Cav*_ = 2.5) were back-calculated from reported *ψ*_50_ and slope values to illustrate compression and stretching biases. The OV curve (red, *ψ*_50_ = −3.81 MPa) exhibits late detection at *ψ*_12_ (−3.17 MPa) and pixel-area saturation at Ψ_88_ (−4.40 MPa). The Cav curve (blue, *ψ*_50_ = −4.16 MPa) shows redundancy buffer at *ψ*_12_ (−2.14 MPa) and residual conductance at *ψ*_88_ (−6.25 MPa). (b) Mathematical intersection. Because the OV curve is compressed (narrow *ψ*-span, steep slope) while the Cav curve is stretched (wide *ψ*-span, gentle slope), and their biases are opposite in direction. Under the stated boundary and endpoint-ordering conditions, the difference function Δ(*ψ*) = *ε*_*OV*_ (*ψ*) - *ε*_*cav*_ (*ψ*) reverses sign from negative (high *ψ*) to positive (low *ψ*), so a zero-crossing is expected. A near-midpoint crossing additionally requires approximately balanced opposing bias contributions; its precise coordinates depend on the relative magnitude of compression and stretching, not by themselves on underlying hydraulic truth. (c) Confidence overlap. The 95% parameter-confidence bands (light red for OV, light blue for Cav) produce an overlap zone (orange shading) around the intersection. This demonstrates that the reported *ψ*_50_ “agreement” (Δ*ψ*_50_ = 0.35 MPa) is statistically indistinguishable from random overlap of two independent curves. The vertical grey bar marks the *ψ*_50_ convergence zone reported in the literature; this zone is contained entirely within the confidence overlap, rendering convergence claims statistically unverifiable without independent evidence. (d) Directional prediction. When OV algorithms are improved to recover suppressed fine-vein embolism events (dashed red curve, decompressed OV), the curve expands bidirectionally: its *ψ*_12_ shifts towards 0 (earlier detection) while its *ψ*_88_ shifts towards more negative potentials (later saturation). This decompression shifts the curve away from the Cav *ψ*_50_ zone (grey star), rather than converging with Cav. This predicted directional offset challenges the hypothesis that Cav represents a biological anchor and illustrates how an apparent convergence zone can arise from intersecting bias functions. Full derivation and parameterization details are provided in Notes S1, Section 2.6.

All seven methods carry distinct biases and boundary conditions (Tables 1 and 2), so their outputs need not be interchangeable estimates of one true vulnerability curve. This challenges the method-equivalence hypothesis: numerical agreement at *ψ*_50_ cannot by itself validate the assumed equivalence between a proxy and hydraulic conductance loss (e.g., PEP = PLC for OV; PAD = PLC for pneumatic methods; Brodribb *et al*., 2016; Pereira *et al*., 2016). We therefore test whether a method’s signal is consistent with water-mass balance and predicts live physiological decline, rather than whether its *ψ*_50_ matches another method’s. We call this functional validation; Section 2.5 defines it specifically.

**Table 2.** Bias profiles of the seven hydraulic methods and the structural sources of apparent *ψ*_50_ convergence.

| Method | Curve morphology | *Ψ*<sub>12</sub> bias | *Ψ*<sub>88</sub> bias | Primary bias sources |
|---|---|---|---|---|
| OV | Compressive (steep) | Delayed (away from 0) or advanced (towards 0), depending on study, species, organ and anatomical context; both directions occurred within every anatomical group | Early saturation (towards 0) | Rigid thresholds suppress fine-vein embolism (Giese *et al.*, 2024); pixel-area saturation (Feng *et al.*, 2023); limited detection depth in conifers (Losso *et al.*, 2025); *K*<sub>OX</sub> blindness (Scoffoni *et al.*, 2017) |
| Cav | Tensile (gentle) | Advanced (towards 0) due to redundancy buffer | Delayed (away from 0) due to residual conductance | Open-vessel artifact (Choat *et al.*, 2010; Sperry *et al.*, 2012); redundancy buffer from parallel pathways (Cochard *et al.*, 2013; Venturas *et al.*, 2019; Pratt *et al.*, 2020); residual flow through pit membranes (Cochard et al., 2013); pre-existing embolism (Rimer *et al.*, 2026) |
| µCT | Species-dependent | Variable (resolution limit) | Variable (fixation artifacts) | Resolution limit makes small vessels and pit membranes invisible (Pratt *et al.*, 2020); Hagen–Poiseuille neglects pits and network effects (Wason *et al.*, 2021); native vs induced embolism ambiguity (Wheeler *et al.*, 2013; Choat *et al.*, 2016); radiation damage (Petruzzellis *et al.*, 2018) |
| Pne | Early segment compressed | Advanced (towards 0) due to cut-edge gas diffusion | Not well constrained | Residual xylem sap causes artifactual early gas discharge (Miranda *et al.*, 2026); cut-open surface acts as permanent gas source (Pereira *et al.*, 2016; Miranda *et al.*, 2026); non-xylem gas release (West *et al.*, 2024) |
| BD | Intermediate | Advanced (towards 0) due to open-vessel artifact | Delayed (away from 0) due to dehydration-rate dependence | Rehydration-induced refilling generates artificially low PLC (TrifilÒ *et al.*, 2014); loss of root pressure; dehydration rate affects air-seeding kinetics (Cochard *et al.*, 2013); cut-open vessels accelerate gas diffusion (Wheeler *et al.*, 2013; Torres-Ruiz *et al.*, 2015) |
| AI | Extremely tensile | Advanced (towards 0) due to forced injection | Delayed (away from 0) due to gas penetration threshold | High-pressure forced injection overestimates resistance; artificial gas source at injection point (Cochard et al., 2013) |
| UAE | Not fixed | Variable | Variable | Events not exclusive to xylem embolism (Cochard *et al.*, 2013); cm-scale integration, no conduit attribution (Losso *et al.*, 2025); event count vs PLC not fixed (Manoharan & Pammenter, 2005) |

Note: References indicate a representative source for each mechanism; where a review is cited, the original primary sources are provided in the review. The mechanisms listed are the proposed structural and procedural origins of the method-specific bias functions *ε*(*Ψ*). They are not universal correction factors. References indicate the primary source of each mechanism. The opposite-sign bias profiles of OV (compressive) and Cav (tensile) provide the mathematical basis for apparent *Ψ*<sub>50</sub> convergence, as formalized in Section 3. *Ψ*<sub>12</sub> bias direction for OV varied among studies and within anatomical groups and should not be treated as a universal constant. UAE is included for completeness; its event-count output cannot be directly compared with cumulative water loss.

The article is organized as follows: Section 2 (Description) develops the geometric framework, describes the meta-analytic dataset, examines the method-equivalence hypothesis, and proposes the functional validation framework; Section 3 (Results) presents the meta-analytic evidence; Section 4 (Discussion) discusses inferential advantages, method independence, future directions, and implications; Section 5 concludes. Figs. 1–3 provide conceptual and empirical support throughout.

## 2. Description

### 2.1 The seven methods and their boundary conditions

We propose four descriptive dimensions for classifying methods (Table 1): (1) *in-vivo* versus excised; (2) dynamic versus static; (3) intact versus destructive; (4) structure versus function. A fifth, anatomical dimension (Ennajeh *et al*., 2011; Cochard *et al*., 2013; Sergent *et al*., 2020)—is critical: the direction and magnitude of method-specific bias vary with wood anatomy (ring-porous versus diffuse-porous angiosperms, tracheid-bearing conifers, graminoid monocots), rendering universal correction factors infeasible. Table 1 positions the seven methods across these dimensions. Table 2 summarizes their contrasting bias profiles and the structural mechanisms that generate them.

The seven methods occupy different physiological and physical positions (Tables 1 and 2). OV and Cav illustrate how opposite compression and stretching biases can generate an intersection without biological anchoring; detailed method-specific evidence is provided in Notes S1, Section 4.2.

### 2.2 Bias-function models and geometric framework (details see Notes S1)

The geometric argument has two levels. Even for two methods applied to the same organ and tissue, opposite biases can make their curves intersect without establishing biological correspondence. Real comparisons add differences in organ, excision and physiological state. Thus, cross-method *ψ*_50_ agreement requires independent evidence before it can be interpreted as validation.

For clarity of exposition, we use OV and Cav as a representative extreme pair, because their biases are opposite in sign and largest in amplitude. The same argument applies to any two methods with opposite-sign bias functions, including pairs in which μCT serves as the reference (e.g., Pratt et al., 2020; formal generalization in Notes S1, Section 1.4).

#### 2.2.1 Bias-function models

Let *ψ* denote xylem water potential (MPa), and let Φ_*true*_(*ψ*) be the unobservable true function of hydraulic conductance loss under *in-vivo* transpiration conditions, modelled as a Weibull cumulative distribution function satisfying Φ_*true*_(*ψ*)(0) = 0% and Φ_*true*_(*ψ*)(*ψ* → −∞) = 100%. The measured outputs of OV and Cav (representative extreme pair) can be expressed as:

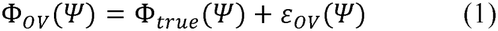

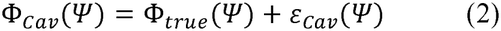

where *ε*_*OV*_ and *ε*_*Cav*_ are the systematic bias functions of the two methods.

We hypothesize compression-type OV bias in the contexts considered here: threshold suppression can delay *ψ*_12_, whereas pixel-area saturation can advance *ψ*_88_, narrowing the *ψ*-span (Brodribb *et al*., 2017; Cardoso *et al*., 2022; Feng *et al*., 2023; Peters & Choat, 2025). Cav may show the opposite pattern through early redundancy buffering and late residual conductance (Fig. 1a). These directions are context-dependent and can reverse with anatomy (e.g., conifers; Losso *et al*., 2025) or induction protocol (Venturas *et al*., 2019); they are hypotheses for the geometric model, not universal method constants.

These bias directions are anatomy-dependent. In conifers, OV samples only peripheral xylem and its bias sign can reverse (Losso *et al*., 2025). The geometric intersection therefore applies only where the endpoint-ordering condition holds; ring-porous species may show a weaker midpoint pattern (Notes S1, Section 1.5 and Table S10). Statistical uncertainty remains relevant regardless of whether an intersection occurs.

#### 2.2.2 Geometric analysis

Let Φ_*OV*_ and Φ_*Cav*_ be continuous, strictly monotonic functions on *ψ* ≤ 0 with range [0, 100], and define D(*ψ*) = Φ_*OV*_ (*ψ*) − Φ_*Cav*_ (*ψ*). Provided D(*ψ*) has opposite signs at the hydrated and dry endpoints, continuity guarantees at least one intersection. A mid-range intersection is not guaranteed: it additionally requires approximately balanced bias magnitudes. The intersection coordinate therefore reflects relative bias strength, not a shared biological truth. The full proof is given in Notes S1, Sections 2.1–2.4. For the *Pinus halepensis* parameters of Feng *et al*. (2023), the linearized intersection is 39.2% for the two-point chord through *ψ*_12_ and *ψ*_88_ (Fig. 1b) and 40.4% for the reported-slope/*ψ*_50_ anchor, with 95% confidence intervals of approximately 32–47% and 30–50%, respectively (Notes S1, Sections 2.6–2.7). This does not conflict with Feng et al. (2023)’s report of no significant difference in *ψ*_50_ among methods: their test compares point estimates, whereas the intersection is an algebraic property of curves with different slopes and endpoints.

At the leaf level, the same compression–stretching asymmetry can arise when OV is compared with leaf hydraulic conductance (Fig. 2; Scoffoni *et al*., 2012; Scoffoni *et al*., 2017; Ocheltree *et al*., 2020). OV can be compressed by threshold suppression in fine veins and pixel-area saturation, whereas leaf hydraulic conductance can be stretched by extra-xylary contributions that maintain partial function after major vein embolism; their intersection, again, carries no biological anchoring.

**Fig. 2.**
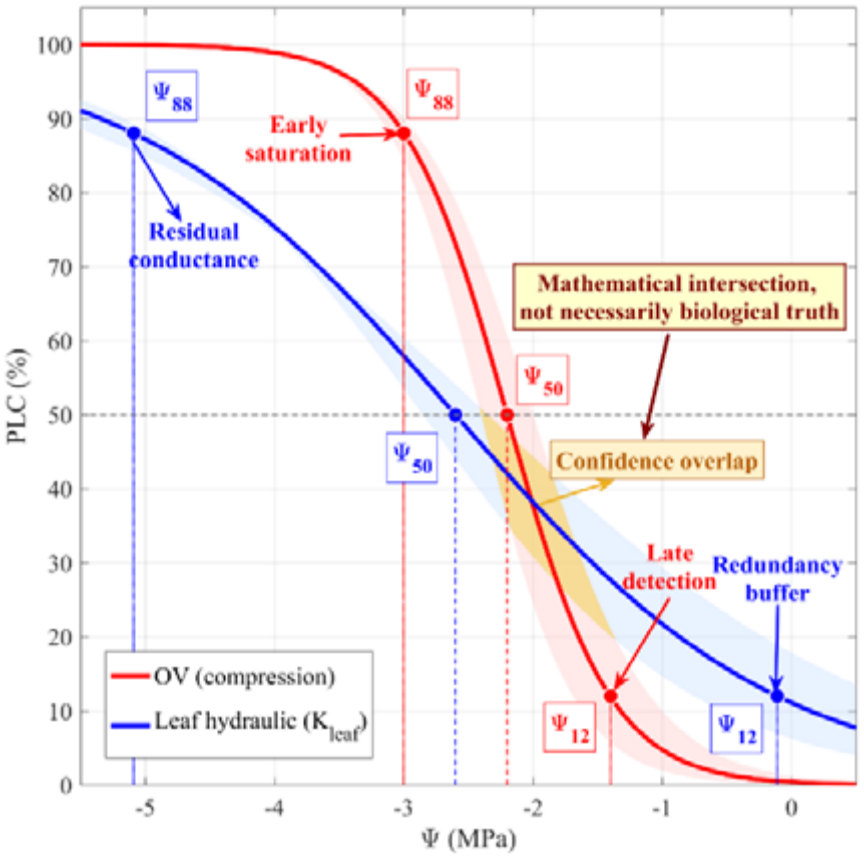
The same conditional convergence mechanism illustrated at the leaf level. *Conceptual* Weibull vulnerability curves illustrating the compression–stretching asymmetry between leaf optical vulnerability (OV, red: c = 3.5, *ψ*_50_ = −2.20 MPa) and leaf hydraulic conductance *(K*_leaf_, blue: c = 1.5, *ψ*_50_ = −2.60 MPa). Parameters are chosen to reflect the qualitative contrast documented in broadleaf angiosperms: OV curves are typically steeper (higher c) due to threshold suppression and pixel saturation (Brodribb *et al*., 2016), whereas *K*_leaf_ curves are shallower (lower c) due to extra-xylary conductance contributions (Scoffoni *et al*., 2012). The OV curve exhibits late detection at *ψ*_12_, consistent with OV’s suppression of early embolism events in fine veins until substantial *K*_leaf_ decline has already occurred (Ocheltree *et al*., 2020). The *K*_leaf_ curve shows the opposite bias: apparent early vulnerability at *ψ*_12_ and residual conductance at *ψ*_88_, driven by extra-xylary water pathways that maintain partial hydraulic function even after major vein embolism (Scoffoni *et al*., 2012; Scoffoni *et al*., 2017). As at the stem level, under the stated boundary and opposite-sign bias conditions, these opposing asymmetries favor an intersection lacking biological anchoring; a near-midpoint location additionally requires approximately balanced bias contributions. The 95% confidence overlap (orange) reveals that the *ψ*_50_ “agreement” is within statistical uncertainty. Algorithmic improvements that recover fine-vein embolism are theoretically predicted to shift the OV curve rightward (toward less negative water potentials), potentially improving prediction of synchronous leaf gas exchange without necessarily converging onto the *K*_leaf_ *ψ*_50_, illustrating how the traditional convergence zone can arise from method-specific bias functions across organ levels.

#### 2.2.3 Statistical indistinguishability

Confidence-interval overlap is independent of the geometric argument. It indicates that a *ψ*_50_ difference is unresolved at the stated precision; it does not demonstrate equivalence, biological convergence or random overlap (Fig. 1c). Conversely, non-overlap does not by itself establish functional non-equivalence. Full-curve estimates and their uncertainty are therefore required (formulae and examples in Notes S1, Section 3).

#### 2.2.4 Directional displacement as a testable prediction

If improved OV algorithms recover suppressed fine-vein embolism, the OV curve should decompress: *ψ*_12_ shifts toward zero, *ψ*_88_ away from zero, and the overall *ψ*-span expands (Fig. 1d). Because the compression–stretching differential relative to Cav is reduced, the intersection of the decompressed OV curve with the Cav curve should move away from the 50% midpoint. This is a conditional, directional prediction under the stated compression–stretching model; movement away from the midpoint would be consistent with intersecting bias functions, but would not by itself falsify Cav or identify a biological anchor. The prediction requires empirical testing, especially in diffuse-porous angiosperm stems (Notes S1, Section 4).

### 2.3 Meta-analysis data and statistics

This meta-analysis aimed to compare the outputs of different methods applied to the same species and the same organ. Records were included only if they satisfied three criteria: (i) same species; (ii) same organ (either stem or leaf); (iii) at least two different methods used to construct vulnerability curves. Cross-organ (leaf vs. stem), cross-species, and same-method variant records (e.g., different dehydration rates or centrifugation speeds) were excluded. The final dataset comprised 68 same-species, same-organ method-pair comparisons from 15 studies. *ψ*_50_ was available for all 68 records; *ψ*_12_ for 27 records; *ψ*_88_ for 44 records; and *s*_*app*_ for 27 records (Dataset S1).

For Cross-method comparison (all method-pair comparisons), differences were quantified as absolute values, because the magnitude rather than the direction of divergence was of interest:

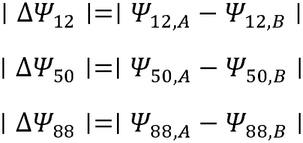

When slope or the Weibull shape parameter c was not directly reported, an apparent slope was calculated as:

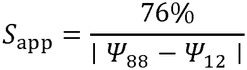

This proxy does not assume curve symmetry and deviates by <4% from reported s values for symmetric sigmoidal curves (validation details in Dataset A). *s*_*app*_ was available for 27 records in Cross-method comparison.

For OV-specific comparisons (OV vs. reference method), all differences were oriented as (Dataset S2):

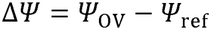

Positive values indicate that OV is less negative (more vulnerable / earlier detection), while negative values indicate that OV is more negative (more resistant / later detection).

Because *ψ* and slope have different units, direct comparison of  | Δ*ψ* | and  | Δ*s*_*app*_| is not valid. Therefore, relative divergence was calculated for each parameter X as:

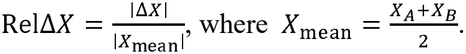

This yields dimensionless relative differences that can be compared between *ψ* thresholds and slope.

Absolute threshold differences were compared using Kruskal–Wallis and unadjusted pairwise Mann–Whitney U tests; paired OV-specific relative divergence was tested with a Wilcoxon signed-rank test. Significance categories were taken from source studies. Non-zero apparent-slope differences describe estimated divergence, not new slope-significance tests. The meta-analysis tests whether observations match the geometric prediction; it cannot identify the causes of method bias.

### 2.4 Method-equivalence hypotheses and the missing gold standard

The method-equivalence hypothesis assumes that different methods’ outputs are interchangeable estimates of the same underlying “true” vulnerability (Cochard *et al*., 2013; Savi, 2023). However, the seven methods measure different physical quantities under different boundary conditions (Table 1) and each carries a distinct systematic bias (Table 2). Many method pairs are therefore not commensurable, and the common assumption that a method’s proxy—PEP for OV, PAD for Pne, Kt for μCT, or AE for UAE—can be equated to PLC is physically incomplete (Tyree & Dixon, 1983; Brodribb *et al*., 2016; Choat *et al*., 2016; Pereira *et al*., 2016). None of these equivalences has been validated against live physiological function.

A deeper problem is that no method can directly measure functional conductance loss in an intact, transpiring plant. Each method measures a proxy under method-specific conditions, ranging from intact/transpiring (OV) to excised/artificial (Cav, BD); none provides an absolute anchor. The field’s historical reliance on Cav or bench-top dehydration as a “reference” is therefore untested (Venturas *et al*., 2019). As shown geometrically in Section 2.2, calibrating one biased method against another cannot establish an absolute reference point.

Cross-method calibration therefore lacks an external anchor. This is not a technical limitation but a conceptual gap: the validation question—does a measured signal predict live physiological decline?—remains open. Section 2.5 proposes an operational framework to address this gap.

### 2.5 Functional validation framework

We use “functional validation” here in a specific sense: consistency with water-mass balance and live gas exchange in the same control volume, not cross-method agreement in *ψ*_50_.

#### 2.5.1 Operational reconstruction: from numerical equivalence to functional prediction

The geometric argument in Section 2.2 was developed for stem-level methods, but it extends to the leaf level (Section 2.2.2; Fig. 2). This extension is essential because functional validation must be implemented in leaves: gas exchange and stomatal regulation occur there, and leaf-level measurements are required to test whether 100 − PEP predicts live physiological decline. With this in mind, we propose the following operational reconstruction: rather than asking whether one method’s output is numerically equivalent to another’s, we test whether a method’s functional tissue proportion index (e.g., 100 − PEP in OV) predicts live physiological decline.

The framework is method-agnostic in principle: any technique that provides a live functional tissue proportion index and can be spatially and temporally matched with gas-exchange measurements is, in principle, amenable to it. In practice, we implement the screen here for optical vulnerability (OV), because OV is currently the only available method that satisfies the spatial-matching and live-tissue requirements (Section 2.5.2). This spatial-matching requirement is definitional, not derived from any specific method: without it, the timing of embolism relative to stomatal closure cannot be established, and the physical-conservation relation cannot be evaluated. The framework proposes a single formal criterion: the physical-conservation criterion, the minimum threshold of algorithmic self-consistency. The remainder of this section develops the theoretical basis for this criterion. A higher-level temporal-coupling analysis is discussed as a future direction (Section 2.5.7).

This optical framework implies a classification problem that has been overlooked. Differencing any two frames yields three mutually exclusive pixel-level states—decreased (ΔI < 0), unchanged (ΔI ≈ 0), and increased (ΔI > 0) grayscale—yet traditional segmentation algorithms register only the first. They remain silent on the physiological state of the other two classes: does unchanged tissue retain hydraulic connection and photosynthetic activity, and what does increased grayscale represent—anatomically or as an optical artefact? This “embolism-only” detection logic renders 100 − PEP a physiologically uncalibrated residual rather than a functionally validated proportion of active tissue.

#### 2.5.2 Method screening: OV as the only currently available platform for the same-region screen

The spatial- and temporal-matching requirement eliminates most existing methods. Cav, BD, AI, and Pne require excision and destructive sampling (Sperry *et al*., 1988; Cochard, 2002; Cochard *et al*., 2013; Pereira *et al*., 2016); μCT can image intact plants but is constrained by radiation dose and cumulative damage (Petruzzellis *et al*., 2018), low temporal resolution, and difficulty in simultaneous gas-exchange connection, so it cannot provide continuous monitoring of the same leaf region; UAE provides dynamic, non-destructive event detection but yields acoustic event counts rather than a functional tissue proportion index, and lacks spatial localization (Cochard *et al*., 2013; Losso *et al*., 2025).

Among existing methods, OV is currently the only one that provides direct visual observation of air–liquid interfaces in intact, transpiring leaves (Brodribb *et al*., 2016; Hochberg *et al*., 2017; Cardoso *et al*., 2022), and thus the only currently available platform on which the same-region screen can be implemented. This does not make OV “more accurate” in an absolute sense; it makes OV the only currently available method that satisfies the definitional requirements of the screen. The framework remains method-agnostic in principle and could be extended to other live, same-region functional indices as they become available. Emerging technologies—thermal imaging for stomatal conductance and chlorophyll fluorescence for photosynthetic decline (Chaerle *et al*., 2007; McAusland *et al*., 2013)—could be synchronized with OV to enable continuous field validation.

However, traditional OV algorithms carry two limitations that must be addressed before the framework can be implemented.

#### 2.5.3 First algorithmic limitation: increment gating in Cavitools and global thresholding in OSOV can suppress early embolism detection

The widely cited conclusion that embolism begins only after stomatal closure (Hochberg *et al*., 2017; Creek *et al*., 2019) rests largely on measurements from traditional OV algorithms in the studies cited. Yet method-comparison studies show that OV-based estimates can differ systematically from net-state methods, and the direction of this difference is not constant: it depends on species, organ, and xylem depth observed. In some cases OV *ψ*_12_ is more negative than Cav, hydraulic, or Pne *ψ*_12_ (delayed detection; Pratt *et al*., 2020; Guan *et al*., 2021; Feng *et al*., 2023; West *et al*., 2024; Miranda *et al*., 2026); in others it is less negative (advanced detection; e.g., Losso et al., 2025). This directional dependency raises a methodological-dependence concern: if traditional OV algorithms can differ systematically from other methods—and the direction of the difference itself varies—then OV-only evidence cannot independently establish that embolism begins after stomatal closure; the apparent delay may be an algorithmic or anatomical artifact rather than a biological sequence.

Two architectures matter. OSOV uses global grayscale thresholding, outlier removal and manual cleaning, which can remove weak early signals without a hard-coded morphological classifier (Brodribb *et al*., 2016). Cavitools instead gates adjacent-frame increments using fixed grayscale and median-filter settings and accumulates surviving pixels (Giese *et al*., 2024). Slowly developing or spatially small events may therefore fall below an increment gate, with effects dependent on sampling interval. Because air entry begins at nanoscale pit-membrane constrictions, early events can be intrinsically small (Kaack et al., 2021). This supplies a plausible detection mechanism, not direct multi-species proof of bias.

These limitations may contribute to an apparent embolism-after-stomatal-closure chronology and to steeper OV curves in the early dehydration phase, where threshold suppression can push *ψ*_12_ toward more negative values. The effects are not uniform, however; in conifers, shallow light penetration can shift thresholds in the opposite direction (Losso *et al*., 2025). This limitation concerns early fine-vein embolism and does not imply uniform underestimation by traditional OV at all stages. It is the first of two algorithmic limitations; the second, which can pull *ψ*_88_ toward less negative values at a later dehydration stage, is treated in Section 2.5.5. Its physical basis—refilling within a non-closed optical window—is developed first in Section 2.5.4.

#### 2.5.4 Same-region water-balance analysis: from whole-leaf to window scale

Consider a leaf under controlled dehydration. Taking the whole leaf as the control volume, the water balance is (Nobel, 2009):

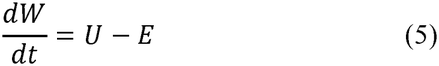

where *W* is leaf water content per area, *U* is water supply from the plant, and E is transpiration. Integrating gives Δ*W*_net_ =*∫* (*E* − *U*) *dt*. For an excised leaf or severed xylem supply, *U* → 0, so Δ*W* = *∫ E dt*. For an intact plant, *U* cannot be assumed zero. This whole-leaf formulation is conceptual; PEP is measured at the window scale.

A leaf is placed in an optical chamber (e.g., Cavicams) imaging a defined region (Ω), while a gas-exchange system (e.g., LI-6800) measures transpiration from the same region, assuming spatial matching between the two. The window water balance is:

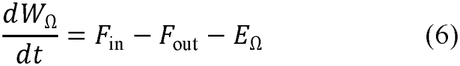

where *F*_in_ and *F*_out_ are lateral water fluxes into and out of the optical window, and *E*_Ω_ is directly measured window transpiration. There is no independent *U*_Ω_ term at the window scale; whole-leaf xylem supply enters the window through *F*_in_. The window net water loss is:

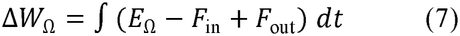

Because *F*_*i*n_ - *F*_out_ is generally non-zero, the window is not closed. Light may enhance local transpiration and lower window water potential, promoting lateral influx (*F*_in_ > *F*_out_). Temperature gradients within the window are generally small and are not the primary driver of lateral flow. When conduits embolize, local water potential and pressure balance change, and surrounding water may enter embolized conduits—refilling. If refilling occurs, the optical embolism signal decreases (*d*PEP/*dt*< 0).

Refilling differs between excised and intact material. Intact plants have root water supply and vessel-associated cell activity that can enhance refilling (Gleason *et al*., 2017; Schenk *et al*., 2021), but refilling is species-specific and may be negligible even in intact plants (Knipfer *et al*., 2017). Excised stems can also refill without root pressure via osmotically mediated water influx (Brodersen & McElrone, 2013; Knipfer *et al*., 2016). The framework does not assume refilling is universal; it only requires that the algorithm detect it when it occurs. Refilling potential generally declines as dehydration progresses, because the water-potential gradient between the embolized conduits and the surrounding tissue decreases as both dehydrate. In the early stage, the absolute magnitude of refilling is limited because embolism area is still small; in the late stage, refilling declines because the surrounding tissue can no longer supply water. Its relative contribution to the cumulative signal is therefore largest in the middle stage, when embolism is substantial and surrounding tissue still retains some water. However, the requirement for bidirectional detection does not depend on dehydration stage, as long as refilling occurs at any stage.

In general, the window is not a closed system: *F*_in_ - *F*_out_ is non-zero, and Δ*W*_Ω_ must be written as *∫* (*E*_Ω_ - *F*_in_ + *F*_out_) *dt*. However, for a small window whose surrounding tissue remains wetter than the window, the net lateral flux is negligible relative to transpiration, so

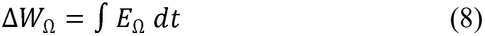

This approximation is justified by the small window size (typically a few cm^2^ relative to the whole leaf) and by the fact that the entire leaf is under net dehydration, so lateral water exchange cannot compensate for transpiration loss. This approximation concerns the net lateral flux only; it does not imply that local refilling is absent, because refilling is a local process that can occur even when net water exchange is zero. Thus, whenever refilling occurs, a unidirectional algorithm systematically overestimates net embolism, regardless of *F*_in_ *- F*_out_. In the early stage, however, the refilling-related overestimation is small because embolism area is still limited, and the net bias is dominated by the opposite effect of increment gating / threshold suppression, which suppresses early embolism detection. The net bias in the low-Δ*W*_Ω_ region therefore depends on the balance between these two coexisting limitations, with increment gating / threshold suppression dominating when embolism events are small and non-elongated, and ignored refilling dominating when embolism is substantial and surrounding tissue still retains water.

In the transmitted-light OV framework, embolized conduits appear dark through light scattering at air–water interfaces, while their downstream mesophyll darkens through turgor loss and palisade-cell collapse, which decreases light transmittance and increases absorptance (Brodribb *et al*., 2016; Brodribb *et al*., 2021). This darkening is reversible in regions without cavitation but permanent in regions close to cavitation events; what is irreversible is the downstream photosynthetic damage and cell death (Fv/Fm collapse, necrosis), not the optical signal itself. The optical signal therefore carries two components of opposite reversibility—a reversible turgor-related component and an irreversible embolism-proximal component.

Brightening is not a hypothetical event: in the recovery experiments of (Brodribb *et al*., 2021), leaves dehydrated under high VPD were returned to low VPD conditions and monitored for a minimum of 15 min, and both leaf width and greyscale intensity recovered—reversible greyscale dynamics observed directly in regions without cavitation. A bidirectional record is therefore required to partition the optical signal into its reversible (turgor-related) and irreversible (embolism-proximal) components—partitioning that a unidirectional pipeline cannot perform by construction.

Two physical requirements follow. First, the algorithm must be bidirectional, recording both darkening (embolism formation) and brightening events—the latter encompassing turgor recovery and, where the local water balance permits, conduit refilling. Second, embolism and transpiration must be measured from the same leaf region, so that Δ*W*_Ω_ and PEP share one control volume. The physical-conservation criterion should use Δ*W*_Ω_; in practice, *∫ E*_Ω_ *dt* serves as a proxy under the stated assumption.

##### One hydraulic state, two observables

Optical and gas-exchange signals sample different phases of the same dehydration process: OV records the optical signature of air–water interfaces as gas enters water-filled conduits, whereas the chamber records transpiration, the vapor-phase water loss that feeds back on xylem tension. Neither is a proxy for the other; both are driven by the shared hidden variable *ψ*. Phase-different observables need not be synchronous—pneumatic gas-discharge detection systematically precedes the OV pixel response (Guan et al., 2021)—so instantaneous correspondence between embolism rate and transpiration rate is not expected. The defensible link is cumulative: transpiration integrates into tension history, and tension history accumulates into embolised area. Any physical-conservation criterion should therefore be phrased in terms of cumulative water loss, not instantaneous flux.

#### 2.5.5 Second algorithmic limitation: unidirectional detection distorts the PEP–Δ*W*_Ω_ relationship

The water-balance analysis above indicates that refilling cannot be assumed negligible in a non-closed optical window. Yet traditional OV algorithms record only embolism accumulation (darkening events) and ignore refilling (brightening events). This is not a passive technical limitation: OV can detect both embolism formation and refilling—the algorithm simply chooses not to record the latter.

Traditional OV pipelines accumulate detected events, whereas Cav, BD and Pne respond to a current net state: refilling can restore conductance or reduce gas discharge. Increment gating also makes recorded events dependent on sampling interval, while an event sum normalized to its endpoint is not automatically commensurable with state-relative PLC = (*K*_0_ − *K*_t_)/*K*_0_. Calibration may improve a specified comparison, but cannot be assumed to recover missed events or net-state information. The contrast is therefore between cumulative-event recording and net-state measurement; its magnitude depends on refilling and acquisition protocol rather than following a universal stage-specific pattern.

This difference in measurement philosophy may contribute to the systematic offset between traditional OV *ψ*_12_ and Cav, hydraulic, or pneumatic *ψ*_12_ (Pratt *et al*., 2020; Guan *et al*., 2021; Feng *et al*., 2023; West *et al*., 2024; Miranda *et al*., 2026), although the direction of this offset is not constant and depends on species, organ, and xylem depth (Section 2.5.3). It is not that OV detects embolism later—it is that OV records a different quantity, one that is biased toward cumulative events rather than net state.

Both algorithmic limitations operate throughout the dehydration process, but their relative contributions shift with dehydration stage. Across dehydration, threshold suppression and ignored refilling can act simultaneously but with different relative magnitudes. Early small events are most vulnerable to missed detection, tending to underestimate PEP, whereas unrecorded refilling can inflate cumulative PEP relative to net embolism once embolized area and available surrounding water are sufficient. Their balance may shift *ψ*_12_ and *ψ*_88_ in opposite directions and steepen the apparent curve (Feng *et al*., 2023; Peters & Choat, 2025), but the sign and stage dependence are conditional on anatomy, water supply and acquisition settings. Bidirectional detection is required throughout dehydration whenever reversible optical changes or refilling can occur; it is not justified only for a presumed middle stage.

Once both limitations are corrected—through bidirectional detection (recording both embolism and refilling) and spatial matching—the PEP–Δ*W*_Ω_ relationship becomes physically constrained rather than artifactually distorted. In species and conditions where embolism initiation precedes complete stomatal closure, PEP should begin to increase during the pre-closure phase, when Δ*W*_Ω_ grows rapidly, and should continue to increase after closure as long as embolism spreads, even though Δ*W*_Ω_ then grows slowly. In species where stomatal closure precedes embolism initiation, the same expectation applies from the point of embolism initiation onward. The expected relationship is therefore not necessarily strict proportionality, PEP ∝ Δ*W*_Ω_, but a monotonic, positive association between PEP and Δ*W*_Ω_ after embolism initiation, with a significantly positive slope. This expectation is the basis for the physical-conservation criterion.

#### 2.5.6 The physical-conservation criterion (minimum threshold)

The physical-conservation criterion tests whether PEP increases with cumulative water loss Δ*W*_Ω_ with a significantly positive slope (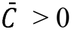) over the dehydration window after a true pre-embolism plateau has been accounted for. A segmented or change-point regression is therefore preferable to a single regression forced across the entire window, because PEP ≈ 0 before embolism initiation may be physically real rather than an algorithm artefact. Failure to establish a significantly positive 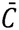 after embolism initiation is a diagnostic outcome rather than automatic grounds for rejection: lateral fluxes, refilling, control-volume mismatch, plateau placement and detection sensitivity must first be evaluated. Only if these alternatives are independently constrained does the result justify rejecting the algorithm within the stated model, without reference to another vulnerability method.

The screening value of this criterion lies not in whether a positive correlation exists—nearly all monotonic vulnerability curves satisfy that—but in whether the slope is significantly greater than zero after embolism initiation. The coupling coefficient 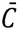 is an apparent slope that integrates the effects of missed early embolism and ignored refilling. A significantly positive 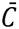 remains a necessary condition, even though its magnitude may be biased by these two limitations; the magnitude of 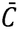 is considered separately as a measure of response sensitivity. In species and conditions where embolism begins before complete stomatal closure, PEP should increase after embolism initiation throughout the remainder of the dehydration window, including the pre-closure phase where Δ*W*_Ω_ grows rapidly. After the pre-embolism plateau has been accounted for, persistent PEP ≈ 0 despite increasing Δ*W*_Ω_ is diagnostic of possible early-signal suppression. It justifies rejection only after plateau placement, control-volume mismatch and the other alternatives stated above have been constrained. Conversely, if PEP increases substantially while ΔW_Ω_ is nearly constant after closure, the slope becomes unstable or the correlation breaks down. This pattern may indicate physical decoupling, but it may also reflect continued embolism with little additional water loss.

Resting validation on conservation rather than on cross-method comparison is not merely a theoretical preference: the state measurements to which optical methods are usually compared carry their own sampling, referencing and calibration uncertainties. Psychrometry samples a reference organ at discrete intervals, and continuous water-potential proxies such as optical dendrometry are geometric signals anchored by sparse pressure-chamber or psychrometer spot calibrations on neighboring organs, with an empirical, organ- and state-dependent proxy-to-potential mapping (Bourbia & Brodribb, 2023; Bourbia *et al*., 2023; Bourbia *et al*., 2025; Harrison Day *et al*., 2026). These limitations are especially relevant to the early segment of the vulnerability curve: during the hydrated, high-transpiration phase, water potential changes rapidly, spot anchors are sparsely distributed per unit change in water potential, and width-based signals can be confounded by growth and turgor, and the calibrations are necessarily empirical and organ-specific (Bourbia & Brodribb, 2023; Bourbia *et al*., 2023; Harrison Day *et al*., 2026). Continuous proxy sampling increases temporal density but does not eliminate calibration uncertainty. Proxy-against-proxy agreement therefore cannot by itself arbitrate between methods. Measuring PEP and Δ*W*_Ω_ in the same leaf region provides an independent mass-balance diagnostic and removes this test’s dependence on an externally reconstructed water-potential axis, although it neither determines absolute water potential nor replaces water-potential measurements when vulnerability parameters such as *ψ*_12_, *ψ*_50_ and *ψ*_88_ are required.

The physical-conservation criterion therefore provides a minimum threshold of algorithmic self-consistency, not a complete validation of the absolute embolism state. This complements, rather than replaces, the existing *in vivo* optical validation (Bourbia & Brodribb, 2023; Bourbia *et al*., 2023; Harrison Day *et al*., 2026). A higher-level temporal-coupling analysis is discussed below as a complementary functional test where applicable (Section 2.5.7).

#### 2.5.7 Future direction: temporal coupling as a higher-level validation

As a future direction, in species and conditions where stomatal closure precedes embolism formation (Hochberg *et al*., 2017; Creek *et al*., 2019), a temporal-coupling analysis does not test whether 100 − PEP predicts the initial decline in *g*_s_—a pre-embolism stress response. Instead, it tests whether, after embolism has been initiated, the trajectory of 100 − PEP is coupled with the further decline in gas exchange (*E, A, g*_s_) as embolism spreads. This analysis would permit lags but would require that the lag pattern be repeatable within a species and consistent with the species’ known drought-response sequence.

In species where stomatal closure is complete before embolism begins, the gas-exchange signal may be too attenuated to detect coupling. In such cases, temporal-coupling analysis may not be applicable, and validation rests on the physical-conservation criterion alone.

#### 2.5.8 The validation ladder and the dynamic nature of 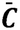 : implications for validation

The framework has four diagnostic levels: (i) spatial–temporal matching within one control volume; (ii) monotonic non-decrease, which checks directional bookkeeping but has little discriminatory power for cumulative measures; (iii) 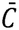 significantly greater than zero after embolism initiation, testing association with dehydration; and (iv) the magnitude of 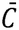, describing response efficiency rather than universal accuracy. Each level addresses a different failure mode, and passing a lower level does not establish the next. Where gas exchange remains measurable, temporal coupling (Section 2.5.7) can provide an additional functional test.

Physical conservation is a minimum internal-consistency screen, not complete validation. 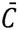 varies with dehydration stage, tissue state, species and anatomy, so a mean slope is a descriptive summary rather than a universal correction factor. PEP cannot be converted to true PLC by a fixed coefficient without independent evidence; functional consistency must be evaluated under the relevant conditions.

Companion papers by Wang et al. (2026), concurrently posted on bioRxiv, provide the window-scale derivation and an empirical implementation of bidirectional detection and algorithm comparison.

#### 2.5.9 Two implementation steps

The framework identifies two steps required for its operational implementation.

##### Step 1: Hardware and algorithm development

Realizing the functional validation framework requires (i) hardware capable of synchronized, same-leaf, same-site monitoring of embolism and gas exchange during dehydration; and (ii) an updated OV algorithm with relaxed geometric thresholds that recover early, small-area fine-vein events (air seeding begins at nanoscale pore constrictions; Kaack et al., 2021) and bidirectional detection capability—able to record both darkening (embolism formation) and brightening events (the latter encompassing turgor recovery and, where the local water balance permits, conduit refilling). Once implemented, this platform can directly test whether embolism onset occurs before or after stomatal closure, and quantify the true magnitude of embolism at the point of stomatal closure. The traditional conclusion that embolism begins only after stomatal closure may in part reflect algorithmic underestimation, but the direction of OV bias is anatomy-dependent (Section 2.5.3); correcting it requires the spatially matched, bidirectional measurements described here.

##### Step 2: Physical-conservation validation

The second step is to apply the physical-conservation screen (Section 2.5.6) to the outputs of the new algorithm. This validation is independent of any external reference method and provides a falsifiable minimum threshold for algorithmic self-consistency.

## 3. Results

The geometric artifact hypothesis predicts that method-specific biases should be most pronounced at the extremes of the vulnerability curve (*ψ*_12_ and *ψ*_88_), where threshold effects, saturation artifacts, and residual conductance dominate, and weakest near the midpoint (*ψ*_50_), where opposite biases may cancel. A systematic survey of the method-comparison literature supports this prediction.

The median ∣ Δ*ψ*_50_ ∣ is 0.54 MPa (range 0.00–2.60 MPa), and the original studies reported significant *ψ*_50_ divergence in 18/68 records (26.5%) (Fig. 3). Across 27 records where *ψ*_12_ could be extracted, the median ∣ Δ*ψ*_12_ ∣ is 0.62 MPa (range 0.02–2.28 MPa), with significant divergence reported in 13/27 records (48.10%) (Fig. 3 and Fig. S1a). Across 44 records where *ψ*_88_ could be extracted, the median ∣ Δ*ψ*_88_ ∣ is 0.72 MPa (range 0.02–4.90 MPa), with significant divergence reported in 16/44 records (36.40%) (Fig. 3 and Fig. S1b). Critically, the median method difference (Fig. 3a) is smallest at *ψ*_50_ (0.54 MPa), 15% larger at *ψ*_12_ (0.62 MPa), and 33% larger at *ψ*_88_ (0.72 MPa). A Kruskal–Wallis test indicated an overall difference among thresholds (P = 0.048); only the *ψ*_50_–*ψ*_88_ comparison was significant (Mann–Whitney P = 0.016); the other two pairwise comparisons were not (both P ≥ 0.168). This midpoint-minimum pattern does not establish method equivalence. A similar pattern occurred in the OV-specific subset (Dataset S2, n = 21), where the median ∣ Δ*ψ*_50_ ∣ (0.50 MPa) is 26% smaller than median ∣ Δ*ψ*_12_ ∣ (0.68 MPa) and 32% smaller than median ∣ Δ*ψ*_88_ ∣ (0.74 MPa), although the overall Kruskal–Wallis test was not significant (P = 0.224) (Fig. S2).

**Fig. 3.**
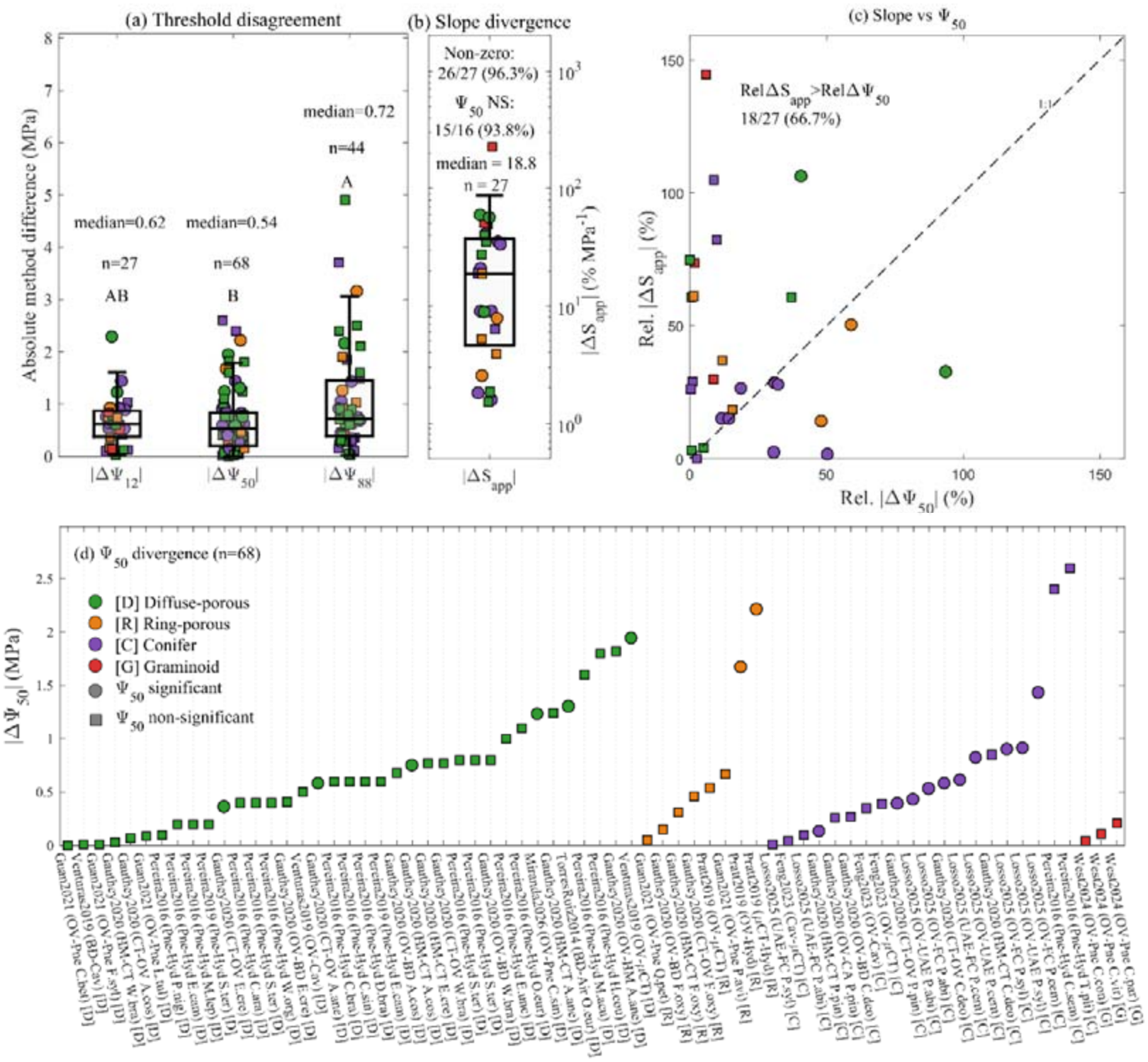
Meta-analytic trend in cross-method disagreement across 68 direct same-organ comparisons from 15 studies. **(a)** Absolute differences in *ψ*_12_ (n = 27; median = 0.62 MPa), *ψ*_50_ (n = 68; median = 0.54 MPa) and *ψ*_88_ (n = 44; median = 0.72 MPa). Box plots show medians (horizontal lines), interquartile ranges (boxes) and 1.5 × IQR whiskers; individual records are jittered. Different uppercase letters indicate significant differences between threshold parameters (pairwise Mann–Whitney U tests). **(b)** Distribution of absolute apparent-slope differences (∣ Δ *s*_*app*_ ∣, log scale; n = 27; median = 18.8% MPa^-1^). Non-zero apparent-slope differences occurred in 26 of 27 records (96.3%), including 15 of 16 records (93.8%) with non-significant *ψ*_50_ divergence. These percentages describe non-zero estimated differences and do not imply that the slope differences themselves were statistically significant. **(c)** Relative apparent-slope divergence versus relative *ψ*_50_ divergence (n = 27). Relative differences were calculated as 100|*a* - *b*|/|(*a* + *b*)/2|, where a and b are the paired method-specific estimates for the same parameter. The dashed line denotes the 1:1 relationship. Relative apparent-slope divergence exceeded relative *ψ*_50_ divergence in 18 of 27 records (66.7%), corresponding to points above the 1:1 line. Slope analyses included only records for which paired *s*_*app*_ estimates were available or could be calculated consistently. **(d)** Absolute *ψ*_50_ differences for all 68 records, sorted by anatomical type and then by magnitude within each type. Marker colours denote wood anatomy: green, diffuse-porous angiosperms (D); orange, ring-porous angiosperms (R); purple, conifers (C); red, graminoid monocots (G). Across all panels, circles and squares denote significant (P < 0.05) and non-significant *ψ*_50_ differences, respectively, as reported in the source studies. Marker shapes always refer to *ψ*_50_, including for points displaying *ψ*_12_, *ψ*_88_ or *s*_*app*_; they do not encode threshold-specific significance for *ψ*_12_ or *ψ*_88_, or significance tests for *s*_*app*_.

The paired slope analysis is consistent with the predicted pattern. Among 16 records without significant *ψ*_50_ divergence, 14 (87.5%) showed greater relative slope than relative *ψ*_50_ divergence (Dataset S1); Dataset S2 showed 11/12 (91.7%). Across all 27 paired records, relative slope divergence exceeded relative *ψ*_50_ divergence in 18/27 (66.7%), with medians of 28.82% and 11.82%, respectively. In Dataset S2, the corresponding proportion was 14/21 (66.7%).

Even more directly, *s*_*app*_ differed between methods in 26/27 records (96.3%) in Dataset S1 (Fig. 3c) and 21/21 records (100%) in Dataset S2 (Fig. S2c). Among the records with non-significant *ψ*_50_ divergence, *s*_*app*_ still differed in 15/16 records (93.8%) in Dataset S1 and 12/12 records (100%) in Dataset S2. Only one record (Losso2025_07) yielded identical *s*_*app*_ because the *ψ*_12_–*ψ*_88_ span happened to be equal between methods. These percentages describe non-zero estimated differences and do not imply statistically significant slope differences. The results show that *ψ*_50_ convergence does not guarantee curve-shape equivalence.

The direction of *ψ*_12_ offset varied with study, species, organ and anatomical context (Fig. S2d). Delayed (more negative) and advanced (less negative) responses both occurred within each anatomical group. For diffuse-porous angiosperms, OV *ψ*_12_ was delayed in 4/6 records and advanced in 2/6; for ring-porous angiosperms, OV *ψ*_12_ was delayed in 2/4 and advanced in 2/4; in conifers, the respective counts were 2/8 delayed and 6/8 advanced; in graminoid monocots, they were 2/3 and 1/3. Across all 21 records, OV *ψ*_12_ was advanced in 11/21 (52.4%) and delayed in 10/21 (47.6%). Thus, no single universal correction can transform PEP into PLC; bias direction and magnitude vary with study, species, organ and anatomical context, not merely with algorithmic settings.

## 4. Discussion

Three findings follow. Opposite endpoint ordering can generate an intersection, but a near-midpoint location requires additional magnitude conditions; *ψ*_50_ agreement is therefore not biological validation. The meta-analysis matches the predicted midpoint-minimum pattern, with median divergences of 0.54, 0.62 and 0.72 MPa at *ψ*_50_, *ψ*_12_ and *ψ*_88_, while slope estimates frequently differed. Finally, OV bias direction varied among studies and within anatomical groups. These patterns motivate functional testing but do not identify the causes of each method’s bias.

What this paper does not claim. We do not propose a new OV method, and we do not claim that OV is invalid. We do not claim to be the first to validate OV *in vivo*; Brodribb *et al*. (2016, 2017), Hochberg *et al*. (2017), Creek e*t al*. (2019), Brodribb *et al*. (2021) and Cardoso *et al*. (2022) established OV as an *in vivo* method and used cross-method agreement or physiological context as validation. What we add is a different validation question: whether *ψ*_50_ agreement can be geometric, and whether the OV signal is consistent with water-mass balance and gas exchange within the same control volume. This complements, rather than replaces, existing *in vivo* OV validation.

### 4.1 Relationship to previous work

Cochard *et al*. (2013) documented contradictory cross-technique results and anatomy-dependent biases. We add a conditional geometric explanation: opposite endpoint ordering guarantees an intersection, while its coordinate depends on relative bias magnitude rather than biological truth. This account is consistent with reports that OV, Cav and μCT can differ in slope and tail thresholds despite similar *ψ*_50_ (Venturas *et al*., 2019; Pratt *et al*., 2020; Feng *et al*., 2023). Consistency with these observations supports plausibility, not causal identification.

Traditional OV thresholds can differ from Cav, hydraulic or pneumatic estimates in either direction (Brodribb *et al*., 2017; Guan *et al*., 2021; Feng *et al*., 2023; West *et al*., 2024; Losso *et al*., 2025; Miranda *et al*., 2026). Increment gating, global thresholding and cumulative-event recording could contribute to these differences, alongside anatomy and experimental conditions. They may also contribute to steeper OV curves (Brodribb et al., 2017; Guan et al., 2021; Feng et al., 2023; West et al., 2024; Losso et al., 2025; Miranda et al., 2026) and to an apparent embolism-after-closure sequence (Hochberg *et al*., 2017; Creek *et al*., 2019), but the present meta-analysis cannot separate these mechanisms from biological variation.

What existing in vivo OV studies have and have not established.

Existing in vivo OV studies established that embolism can be tracked optically in living leaves and compared with stomatal/gas-exchange behavior (Brodribb *et al*., 2016; Brodribb *et al*., 2017; Hochberg *et al*., 2017; Creek *et al*., 2019; Corso *et al*., 2020; Brodribb *et al*., 2021; Cardoso *et al*., 2022; Allen *et al*., 2025). A parallel optical-dendrometry tradition established that leaf or branch dimensions can provide continuous proxies for transpiration and water potential (Bourbia & Brodribb, 2023; Bourbia *et al*., 2023; Bourbia & Brodribb, 2024; Bourbia *et al*., 2025; Harrison Day *et al*., 2026). This tradition is complementary to OV but does not measure embolism and carries its own organ-referencing and calibration uncertainty. OV studies have not, however, fully resolved four boundary conditions: (i) spatial separation between gas-exchange and embolism measurements (Hochberg *et al*., 2017; Creek *et al*., 2019; Corso *et al*., 2020; Allen *et al*., 2025); (ii) physiological-state decoupling caused by light, VPD and temperature; (iii) algorithmic blind spots in Cavitools/OSOV, including unidirectional detection and minor-vein loss; and (iv) organ and temporal mismatch in the water-potential reference. These are boundary conditions for functional validation, not reasons to reject OV; they motivate the same-region water-mass-balance screen proposed here and implemented in the companion studies.

### 4.2 Inferential advantages of predictive validation

The functional framework changes the question from cross-method numerical agreement to consistency with a biological process in the same control volume. It accommodates anatomy-dependent bias directions, but passing the screen does not make a method anatomy-independent or fully validated. Its diagnostic value is that weak or absent coupling prompts tests of control-volume assumptions and detection performance; rejection is justified only after alternative physical explanations are constrained. Temporal coupling, where measurable, could provide an additional test of species-specific lag structure.

### 4.3 The method-independence criterion

Method independence does not imply method interchangeability: optical, hydraulic, μCT and pneumatic outputs should be evaluated by their functional consistency with cumulative water loss and gas exchange rather than pooled as equivalent measures of one species trait. Broad syntheses can remain useful, but method-, organ- and anatomy-stratified analyses would make bias and uncertainty explicit (e.g., Anderegg *et al*., 2016). Records should report full curves and validation status rather than *ψ*_50_ alone (Notes S1, Section 5.2).

### 4.4 Limitations of the functional validation framework

The framework proposed here has several limitations that should be addressed in future work. First, it requires simultaneous, non-invasive measurement of a functional tissue proportion index and gas exchange in the same leaf region. At present, only OV satisfies this requirement; Cav, bench dehydration, air injection, and pneumatic methods require excision, and μCT is constrained by radiation dose and low temporal resolution. The framework is therefore not immediately applicable to all methods.

Second, cross-species evidence for the conservation screen remains limited. When stomatal closure precedes embolism and Δ*W*_Ω_ changes slowly, 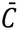 may be unstable or imprecise; temporal coupling may then also be uninformative because gas exchange is attenuated. In such conditions, uncertainty should be reported rather than treating a weak slope as automatic algorithm failure.

Third, legacy OV datasets may lack the bidirectional and fine-vein measurements required here. Companion papers by Wang et al. (2026) describe implementations addressing these requirements.

## 5 Conclusion

This study makes three contributions: (i) a geometric argument showing how apparent *ψ*_50_ convergence can arise from opposite-sign, method-specific bias profiles, with a near-midpoint intersection requiring balanced bias magnitudes rather than a shared biological truth; (ii) a meta-analytic demonstration that method divergence was smallest at the midpoint and greater at the late tail, that apparent slope differed in 96.30% of records, and that the direction of optical bias varied with wood anatomy, precluding universal correction; and (iii) a same-region water-mass-balance screen that complements, rather than replaces, existing *in vivo* optical validation. Together, these results reframe *ψ*_50_ agreement as descriptive evidence rather than a validation anchor, and shift the criterion of validity toward consistency with same-region water-mass balance and gas exchange.

A higher-level test—temporal coupling between 100-PEP and gas exchange—could further test this framework, but its applicability is limited by species-specific timing and the multi-factorial nature of gas-exchange decline. It remains a direction for future work.

We recommend reporting *ψ*_12_, *ψ*_88_ and slope with their uncertainty alongside *ψ*_50_, stratifying syntheses by method and validation status, and prioritizing synchronized *in vivo* measurements. Water-mass-balance tests should evaluate coupling with cumulative water loss while explicitly checking control-volume assumptions; a zero or negative slope is diagnostic rather than automatically fatal. Numerical convergence remains useful descriptive evidence, but it is not a substitute for physiological validation.

## Acknowledgements

This research was funded by the National Natural Science Foundation of China (Nos. 32371662 and 42330503).

## Competing interests

None declared.

## Author contributions

JX conceived the study; JX and ZW collected data, analyzed data and drafted the text; all authors edited the manuscript.

## AI-use disclosure

The conceptual framework, core hypotheses, and experimental platform of this work originated from the authors’ own research program and predate any AI involvement. The key hypotheses of this series—including the *ψ*_50_-convergence / *ψ*_12_-*ψ*_88_-and-slope-divergence pattern across embolism-measurement methods, the spatial and physiological-state decoupling critique of optical-vulnerability studies, and the proposal that embolism estimates should be validated by their coupling with measured water flux and their predictive performance—were first formulated in the authors’ own Chinese-language research documents and manuscript drafts of 2025, which predate any AI involvement. AI assistance entered only at the stage of manuscript development, mathematical formalization, and code implementation. In preparing this manuscript, the authors used the AI assistant Kimi (Moonshot AI) for language polishing and for drafting descriptive text, mathematical derivations, and analysis code under the authors’ direction and repeated verification. AI-assisted code work comprised data-extraction checking, statistical-check scripts, and figure-pipeline maintenance, all independently re-run and verified by the authors against the archived raw data. All research ideas, the conceptual framework, and interpretations are the authors’ own work. All AI-assisted text and code were reviewed, substantially edited, and verified by the authors, who take full responsibility for the content, including every cited reference. No AI tool was used to generate the underlying experimental data, and no AI tool was listed as an author.

## Data availability

The source-verified datasets (Datasets S1 and S2) supporting this review are archived on Figshare at https://doi.org/10.6084/m9.figshare.35306635.

## Notes

https://doi.org/10.6084/m9.figshare.35306635

### Competing Interest Statement

The authors have declared no competing interest.

## References

Allen BS, Stewart JJ, Polutchko SK, Ocheltree TW, Gleason SM. 2025. Long-Term in vivo Observation of Maize Leaf Xylem Embolism, Transpiration and Photosynthesis During Drought and Recovery. Plant, Cell & Environment 48(6): 4114–4125.

Anderegg WRL, Klein T, Bartlett M, Sack L, Pellegrini AFA, Choat B, Jansen S. 2016. Meta-analysis reveals that hydraulic traits explain cross-species patterns of drought-induced tree mortality across the globe. Proceedings of the National Academy of Sciences 113(18): 5024–5029.

Arens MM, Skelton RP, West AG. 2026. Advancing the pneumatic method to assess xylem vulnerability to embolism among distinct growth forms. Plant Biology 28(5): 1385–1398.

Bourbia I, Brodribb TJ. 2023. A new technique for monitoring plant transpiration under field conditions using leaf optical dendrometry. Agricultural and Forest Meteorology 331: 109328.

Bourbia I, Brodribb TJ. 2024. Stomatal response to VPD is not triggered by changes in soil–leaf hydraulic conductance in Arabidopsis or Callitris. New Phytologist 242(2): 444–452.

Bourbia I, Lucani C, Carins-Murphy MR, Gracie A, Brodribb TJ. 2023. In situ characterisation of whole-plant stomatal responses to VPD using leaf optical dendrometry. Plant, Cell & Environment 46(11): 3273–3286.

Bourbia I, Yates LA, Brodribb TJ. 2025. Using long-term field data to quantify water potential regulation in response to VPD and soil moisture in a conifer tree. New Phytologist 246(3): 911–923.

Brodersen C, McElrone A. 2013. Maintenance of xylem Network Transport Capacity: A Review of Embolism Repair in Vascular Plants. Frontiers in plant science Volume 4 – 2013.

Brodersen CR, McElrone AJ, Choat B, Lee EF, Shackel KA, Matthews MA. 2013. In Vivo Visualizations of Drought-Induced Embolism Spread in Vitis vinifera Plant Physiology 161(4): 1820–1829.

Brodribb T, Brodersen CR, Carriqui M, Tonet V, Rodriguez Dominguez C, McAdam S. 2021. Linking xylem network failure with leaf tissue death. New Phytologist 232(1): 68–79.

Brodribb TJ, Carriqui M, Delzon S, Lucani C. 2017. Optical Measurement of Stem Xylem Vulnerability Plant Physiology 174(4): 2054–2061.

Brodribb TJ, Skelton RP, McAdam SA, Bienaimé D, Lucani CJ, Marmottant P. 2016. Visual quantification of embolism reveals leaf vulnerability to hydraulic failure. New Phytologist 209(4): 1403–1409.

Burlett R, Parise C, Capdeville G, Cochard H, Lamarque LJ, King A, Delzon S. 2022. Measuring xylem hydraulic vulnerability for long-vessel species: an improved methodology with the flow centrifugation technique. Annals of Forest Science 79(1): 5.

Cardoso AA, Batz TA, McAdam SAM. 2019. Xylem Embolism Resistance Determines Leaf Mortality during Drought in Persea americana 1 [OPEN]. Plant Physiology 182(1): 547–554.

Cardoso AA, Kane CN, Rimer IM, McAdam SAM. 2022. Seeing is believing: what visualising bubbles in the xylem has revealed about plant hydraulic function. Functional Plant Biology 49(9): 759–772.

Carminati A, Javaux M, Wankmüller FJP, Brodribb TJ. 2026. Soils drive convergence in the regulation of vascular tension in land plants. Science 391(6784): 476–479.

Chaerle L, Leinonen I, Jones HG, Van Der Straeten D. 2007. Monitoring and screening plant populations with combined thermal and chlorophyll fluorescence imaging. Journal of Experimental Botany 58(4): 773–784.

Chen Y-J, Maenpuen P, Zhang Y-J, Barai K, Katabuchi M, Gao H, Kaewkamol S, Tao L-B, Zhang J-L. 2021. Quantifying vulnerability to embolism in tropical trees and lianas using five methods: can discrepancies be explained by xylem structural traits? New Phytologist 229(2): 805–819.

Choat B, Badel E, Burlett R, Delzon S, Cochard H, Jansen S. 2016. Noninvasive Measurement of Vulnerability to Drought-Induced Embolism by X-Ray Microtomography. Plant Physiology 170(1): 273–282.

Choat B, Brodersen CR, McElrone AJ. 2015. Synchrotron X-ray microtomography of xylem embolism in Sequoia sempervirens saplings during cycles of drought and recovery. New Phytologist 205(3): 1095–1105.

Choat B, Drayton WM, Brodersen C, Matthews MA, Shackel KA, Wada H, McElrone AJ. 2010. Measurement of vulnerability to water stress-induced cavitation in grapevine: a comparison of four techniques applied to a long-vesseled species. Plant, Cell & Environment 33(9): 1502–1512.

Choat B, Jansen S, Brodribb TJ, Cochard H, Delzon S, Bhaskar R, Bucci SJ, Feild TS, Gleason SM, Hacke UG, et al. 2012. Global convergence in the vulnerability of forests to drought. Nature 491(7426): 752–755.

Cochard H. 2002. A technique for measuring xylem hydraulic conductance under high negative pressures. Plant, Cell & Environment 25(6): 815–819.

Cochard H, Badel E, Herbette S, Delzon S, Choat B, Jansen S. 2013. Methods for measuring plant vulnerability to cavitation: a critical review. Journal of Experimental Botany 64(15): 4779–4791.

Cochard H, Cruiziat P, Tyree MT. 1992. Use of Positive Pressures to Establish Vulnerability Curves : Further Support for the Air-Seeding Hypothesis and Implications for Pressure-Volume Analysis. Plant Physiology 100(1): 205–209.

Cochard H, Delzon S, Badel E. 2015. X-ray microtomography (micro-CT): a reference technology for high-resolution quantification of xylem embolism in trees. Plant, Cell & Environment 38(1): 201–206.

Corso D, Delzon S, Lamarque LJ, Cochard H, Torres-Ruiz JM, King A, Brodribb T. 2020. Neither xylem collapse, cavitation, or changing leaf conductance drive stomatal closure in wheat. Plant, Cell & Environment 43(4): 854–865.

Creek D, Lamarque LJ, Torres-Ruiz JM, Parise C, Burlett R, Tissue DT, Delzon S. 2019. Xylem embolism in leaves does not occur with open stomata: evidence from direct observations using the optical visualization technique. Journal of Experimental Botany 71(3): 1151–1159.

De Baerdemaeker NJF, Arachchige KNR, Zinkernagel J, Van den Bulcke J, Van Acker J, Schenk HJ, Steppe K. 2019. The stability enigma of hydraulic vulnerability curves: addressing the link between hydraulic conductivity and drought-induced embolism. Tree Physiology 39(10): 1646–1664.

De Boeck K, Steppe K. 2026. Revised method for constructing acoustic vulnerability curves in trees. Tree Physiology 46(13): 54–69.

Ennajeh M, Simões F, Khemira H, Cochard H. 2011. How reliable is the double-ended pressure sleeve technique for assessing xylem vulnerability to cavitation in woody angiosperms? Physiologia Plantarum 142(3): 205–210.

Feng F, Wagner Y, Klein T, Hochberg U. 2023. Xylem resistance to cavitation increases during summer in Pinus halepensis. Plant, Cell & Environment 46(6): 1849–1859.

Gauthey A, Peters JMR, Carins-Murphy MR, Rodriguez-Dominguez CM, Li X, Delzon S, King A, López R, Medlyn BE, Tissue DT, et al. 2020. Visual and hydraulic techniques produce similar estimates of cavitation resistance in woody species. New Phytologist 228(3): 884–897.

Giese M, Ziegler Y, Ruehr N. 2024. CaviTools: Automated processing of xylem cavitation and optical dendrometry image sequences.

Gleason SM, Wiggans DR, Bliss CA, Young JS, Cooper M, Willi KR, Comas LH. 2017. Embolized Stems Recover Overnight in Zea mays: The Role of Soil Water, Root Pressure, and Nighttime Transpiration. Frontiers in plant science Volume 8 – 2017.

Guan X, Pereira L, McAdam SAM, Cao K-F, Jansen S. 2021. No gas source, no problem: Proximity to pre-existing embolism and segmentation affect embolism spreading in angiosperm xylem by gas diffusion. Plant, Cell & Environment 44(5): 1329–1345.

Harrison Day B, Yue C, Zhou Y, Huang R, Choat B. 2026. Optical Dendrometry reliably captures water potential in branches during lab drying. Journal of Plant Hydraulics 11: 1.

Hochberg U, Windt CW, Ponomarenko A, Zhang Y-J, Gersony J, Rockwell FE, Holbrook NM. 2017. Stomatal Closure, Basal Leaf Embolism, and Shedding Protect the Hydraulic Integrity of Grape Stems Plant Physiology 174(2): 764–775.

Kaack L, Weber M, Isasa E, Karimi Z, Li S, Pereira L, Trabi CL, Zhang Y, Schenk HJ, Schuldt B, et al. 2021. Pore constrictions in intervessel pit membranes provide a mechanistic explanation for xylem embolism resistance in angiosperms. New Phytologist 230(5): 1829–1843.

Knipfer T, Cuneo IF, Brodersen CR, McElrone AJ. 2016. In Situ Visualization of the Dynamics in Xylem Embolism Formation and Removal in the Absence of Root Pressure: A Study on Excised Grapevine Stems Plant Physiology 171(2): 1024–1036.

Knipfer T, Cuneo IF, Earles JM, Reyes C, Brodersen CR, McElrone AJ. 2017. Storage Compartments for Capillary Water Rarely Refill in an Intact Woody Plant Plant Physiology 175(4): 1649–1660.

Larter M, Charrier G, Delzon S, Hammond W, Baranger A, Bertrand C, Martin-StPaul N, Kunstler G. 2026. Weak global trade-off between frost and drought resistance in trees. New Phytologist 249(2): 810–828.

Losso A, Feng F, Beikircher B, Mayr S. 2025. Optical observations of embolism in three conifers overestimate the vulnerability of stem xylem to hydraulic dysfunction. Journal of Experimental Botany 76(10): 2864–2873.

Manoharan P, Pammenter W. 2005. Comparison between ultrasonic acoustic emission (UAE) and hydraulically measured loss of hydraulic conductance in Eucalyptus spp. clone GU210. Journal of science of the University of Kelaniya Sri Lanka 2: 85–104.

McAusland L, Davey PA, Kanwal N, Baker NR, Lawson T. 2013. A novel system for spatial and temporal imaging of intrinsic plant water use efficiency. Journal of Experimental Botany 64(16): 4993–5007.

McDowell N, Pockman WT, Allen CD, Breshears DD, Cobb N, Kolb T, Plaut J, Sperry J, West A, Williams DG. 2008. Mechanisms of plant survival and mortality during drought: why do some plants survive while others succumb to drought? New Phytologist 178(4): 719–739.

Miranda MT, Pereira L, Pires GS, Guan X, Silva LM, Kreinert S, Machado EC, Jansen S, Ribeiro RV. 2026. Xylem sap residue in cut-open conduits can affect gas discharge in pneumatic experiments. Tree Physiology 46(13): 70–80.

Nobel PS 2009. Chapter 9 - Plants and Fluxes. Physicochemical and Environmental Plant Physiology (Fourth Edition). San Diego: Academic Press, 438–505.

Ocheltree T, Gleason S, Cao K-F, Jiang G-F. 2020. Loss and recovery of leaf hydraulic conductance: Root pressure, embolism, and extra-xylary resistance. Journal of Plant Hydraulics 7: e–001.

Pereira L, Bittencourt PRL, Oliveira RS, Junior MBM, Barros FV, Ribeiro RV, Mazzafera P. 2016. Plant pneumatics: stem air flow is related to embolism – new perspectives on methods in plant hydraulics. New Phytologist 211(1): 357–370.

Pereira L, Bittencourt PRL, Pacheco VS, Miranda MT, Zhang Y, Oliveira RS, Groenendijk P, Machado EC, Tyree MT, Jansen S, et al. 2020. The Pneumatron: An automated pneumatic apparatus for estimating xylem vulnerability to embolism at high temporal resolution. Plant, Cell & Environment 43(1): 131–142.

Peters JMR, Choat B. 2025. Out on a Limb: Testing the Hydraulic Vulnerability Segmentation Hypothesis in Trees Across Multiple Ecosystems. Plant, Cell & Environment 48(3): 2162–2177.

Petruzzellis F, Di Bonaventura A, Tordoni E, Tomasella M, Natale S, Trifilò P, Tromba G, Di Lillo F, D’Amico L, Bacaro G, et al. 2023. The optical method based on gas injection overestimates leaf vulnerability to xylem embolism in three woody species. Tree Physiology 43(10): 1784–1795.

Petruzzellis F, Pagliarani C, Savi T, Losso A, Cavalletto S, Tromba G, Dullin C, Bär A, Ganthaler A, Miotto A, et al. 2018. The pitfalls of in vivo imaging techniques: evidence for cellular damage caused by synchrotron X-ray computed micro-tomography. New Phytologist 220(1): 104–110.

Pockman WT, Sperry JS, O’Leary JW. 1995. Sustained and significant negative water pressure in xylem. Nature 378(6558): 715–716.

Pratt RB, Castro V, Fickle JC, Jacobsen AL. 2020. Embolism resistance of different aged stems of a California oak species (Quercus douglasii): optical and microCT methods differ from the benchtop-dehydration standard. Tree Physiology 40(1): 5–18.

Rimer IM, Manandhar A, McAdam SAM. 2026. Pre-existing embolism causes reverse vulnerability segmentation in Populus. Journal of Experimental Botany 77(6): 1865–1873.

Savi T. 2023. Plant hydraulics and measurement of vulnerability to embolism formation: a guide for beginners. Die Bodenkultur: Journal of Land Management, Food and Environment 74(2): 65–79.

Schenk HJ, Jansen S, Hölttä T. 2021. Positive pressure in xylem and its role in hydraulic function. New Phytologist 230(1): 27–45.

Scoffoni C, Albuquerque C, Brodersen CR, Townes SV, John GP, Bartlett MK, Buckley TN, McElrone AJ, Sack L. 2017. Outside-Xylem Vulnerability, Not Xylem Embolism, Controls Leaf Hydraulic Decline during Dehydration. Plant Physiology 173(2): 1197–1210.

Scoffoni C, McKown AD, Rawls M, Sack L. 2012. Dynamics of leaf hydraulic conductance with water status: quantification and analysis of species differences under steady state. Journal of Experimental Botany 63(2): 643–658.

Sergent AS, Varela SA, Barigah TS, Badel E, Cochard H, Dalla-Salda G, Delzon S, Fernández ME, Guillemot J, Gyenge J, et al. 2020. A comparison of five methods to assess embolism resistance in trees. Forest Ecology and Management 468: 118175.

Sperry JS. 1986. Relationship of Xylem Embolism to Xylem Pressure Potential, Stomatal Closure, and Shoot Morphology in the Palm Rhapis excelsa. Plant Physiology 80(1): 110–116.

Sperry JS, Christman MA, Torres-Ruiz JM, Taneda H, Smith DD. 2012. Vulnerability curves by centrifugation: is there an open vessel artefact, and are ‘r’ shaped curves necessarily invalid? Plant, Cell & Environment 35(3): 601–610.

Sperry JS, Donnelly JR, Tyree MT. 1988. A method for measuring hydraulic conductivity and embolism in xylem. Plant, Cell & Environment 11(1): 35–40.

Sperry JS, Tyree MT. 1988. Mechanism of Water Stress-Induced Xylem Embolism. Plant Physiology 88(3): 581–587.

Sperry JS, Tyree MT. 1990. Water-stress-induced xylem embolism in three species of conifers. Plant, Cell & Environment 13(5): 427–436.

Stewart JJ, Allen BS, Polutchko SK, Ocheltree TW, Gleason SM. 2025. Xylem embolism refilling revealed in stems of a weedy grass. Proceedings of the National Academy of Sciences 122(13): e2420618122.

Torres-Ruiz JM, Cochard H, Mayr S, Beikircher B, Diaz-Espejo A, Rodriguez-Dominguez CM, Badel E, Fernández JE. 2014. Vulnerability to cavitation in Olea europaea current-year shoots: further evidence of an open-vessel artifact associated with centrifuge and air-injection techniques. Physiologia Plantarum 152(3): 465–474.

Torres-Ruiz JM, Jansen S, Choat B, McElrone AJ, Cochard H, Brodribb TJ, Badel E, Burlett R, Bouche PS, Brodersen CR, et al. 2015. Direct X-Ray Microtomography Observation Confirms the Induction of Embolism upon Xylem Cutting under Tension. Plant Physiology 167(1): 40–43.

TrifilÒ P, Raimondo F, Lo Gullo MA, Barbera PM, Salleo S, Nardini A. 2014. Relax and refill: xylem rehydration prior to hydraulic measurements favours embolism repair in stems and generates artificially low PLC values. Plant, Cell & Environment 37(11): 2491–2499.

Tyree MT, Dixon MA. 1983. Cavitation Events in Thuja occidentalis L.? : Utrasonic Acoustic Emissions from the Sapwood Can Be Measured. Plant Physiology 72(4): 1094–1099.

Venturas MD, Pratt RB, Jacobsen AL, Castro V, Fickle JC, Hacke UG. 2019. Direct comparison of four methods to construct xylem vulnerability curves: Differences among techniques are linked to vessel network characteristics. Plant, Cell & Environment 42(8): 2422–2436.

Wason J, Bouda M, Lee EF, McElrone AJ, Phillips RJ, Shackel KA, Matthews MA, Brodersen C. 2021. Xylem network connectivity and embolism spread in grapevine(Vitis vinifera L.). Plant Physiology 186(1): 373–387.

West AG, Atkins K, van Blerk JJ, Skelton RP. 2024. Assessing vulnerability to embolism and hydraulic safety margins in reed-like Restionaceae. Plant Biology 26(4): 633–646.

Wheeler JK, Huggett BA, Tofte AN, Rockwell FE, Holbrook NM. 2013. Cutting xylem under tension or supersaturated with gas can generate PLC and the appearance of rapid recovery from embolism. Plant, Cell & Environment 36(11): 1938–1949.

