## Supplementary Information for "When does cross-method agreement constitute validation? A geometric and mass-conservation analysis"

The following Supporting Information is available for this article:

**Notes S1** **Geometric analysis and inferential consequences of apparent** $\boldsymbol{\Psi}$**_50_ convergence**

**Fig. S1** **Method divergence at the** $\Psi_{12}$ **and** $\Psi_{88}$ **(Cross-method comparisons)**

**Fig. S2** **OV-specific cross-method disagreement (OV-specific comparisons).**

**Table S1 Dimension 1: Spatial resolution**

**Table S2 Dimension 2: Temporal resolution**

**Table S3 Dimension 3: Organ coverage**

**Table S4 Dimension 4: Hydraulic weighting function**

**Table S5 Dimension 5: Sample preparation**

**Table S6 Dimension 6: Suitability for water-mass-balance testing**

**Table S7 Summary statistics for Cross-method comparison.**

**Table S8 Summary statistics for OV-specific comparisons.**

**Table S9 Summary statistics for cross-method and OV-specific comparisons.**

**Table S10 Age-specific method differences in *Quercus douglasii* (ring-porous; data from Pratt *et al*., 2019).**

**Notes S1 Geometric analysis and inferential consequences of apparent** $\boldsymbol{\Psi}$**_50_ convergence**

1. Bias-function models

1.1 The true vulnerability function

Let $\Psi$ denote xylem water potential (MPa), with $\Psi$ = 0 representing pure water at atmospheric pressure (the physical upper bound) and $\Psi$ < 0 representing tension under transpirational pull. Let $\Phi_{true}(\Psi)$be the unobservable true function of hydraulic conductance loss under *in vivo* transpiration conditions. We model $\Phi_{true}(\Psi)$ as a Weibull cumulative distribution function (Neufeld *et al.*, 1992):

$$\Phi_{true}(\Psi)=100\cdot[1-e^{-(-\Psi/b)^{c}}]$$

where $b$ is the scale parameter and $c$ is the shape parameter. This satisfies the boundary conditions $\Phi_{true}(0) = 0\%$ (fully hydrated, no embolism) and $\Phi_{true}(\Psi\to-\infty) = 100\%$(extreme drought, complete embolism). The parameter $\Psi₅₀$is defined as the water potential at which conductance loss reaches 50%.

For notational brevity, $\Phi_{true}(\Psi)$is expressed on the 0–100 % percent-loss scale, analogous to PLC (percent loss of conductivity). The measured outputs $\Phi_{OV}\left( \Psi\right)$ and $\Phi_{Cav}(\Psi)$ are similarly expressed on this scale, with the understanding that OV’s native output is PEP (percent embolized pixels), operationally treated as an optical proxy for PLC only for the purpose of mathematical comparison. This temporary equivalence does not presuppose biological validity; it is a mathematical convention enabling comparison across methods.

1.2 The OV bias function (compression-type)

The measured output of the optical vulnerability (OV) method can be expressed as:

$$\Phi_{OV}(\Psi)=\Phi_{true}(\Psi)+\varepsilon_{OV}(\Psi)$$

where $\varepsilon_{OV}(\Psi)$ is the systematic bias function of the OV method. Based on the physical characteristics of the algorithm (increment-gated detection via a fixed adjacent-frame grayscale threshold and median filtering, pixel-area saturation), we hypothesize the following bias structure:

**Early suppression (delayed** $\boldsymbol{\Psi}_{\boldsymbol{12}}$**).** In the high-water-potential interval ($\Psi\approx0 to\Psi_{12,true}$), the fixed grayscale threshold applied to the adjacent-frame increment (default 5 gray levels per interval), combined with a fixed median kernel (default 9) that erodes small dispersed clusters, is hypothesized to suppress early embolism events in individual or small clusters of fine-vein conduits (Giese *et al.*, 2024) are hypothesized to suppress early embolism events in individual or small clusters of fine-vein conduits, causing $\varepsilon_{OV}(\Psi)$ < 0 (negative bias, under-detection). Consequently, OV $\Psi_{12}$ shifts away from zero (to more negative potentials) relative to the true value (Kaack *et al.*, 2021).

**Early saturation (advanced** $\boldsymbol{\Psi}_{\boldsymbol{88}}$**).** In the low-water-potential interval, embolized pixel area is hypothesized to reach the detection ceiling of the algorithm, causing the OV curve to saturate at less negative $\Psi$ than the true curve. Consequently, $V_{OV}$ > $V_{true}$ in the tail region, producing $\varepsilon_{OV}(\Psi)$ > 0 (positive bias, over-detection), and OV $\Psi_{88}$ shifts toward zero (to less negative	potentials).

**Global compression.** Because $\Psi_{12}$ moves away from zero while $\Psi_{88}$ moves toward zero, the $\Psi$-span of the OV curve is substantially narrower than that of the true curve — a “compression” along the water-potential axis (Venturas *et al.*, 2019; Gauthey *et al.*, 2020; Feng *et al.*, 2023).

Note on pipeline structure (Cavitools). The preceding bias hypotheses concern the leaf-mode metric pipeline (process_leaf_cavitation): adjacent-frame saturating subtraction, fixed grayscale threshold, and median filtering. A morphological event classifier (minimum cluster area, aspect ratio, axial alignment) exists only in the stem-mode labelling module (process_stem_cavitation), where it labels candidate events for manual artefact cleaning; it never modifies the RelArea curve.

1.3 The cavitron bias function (stretching-type)

The measured output of the centrifuge (cavitron, hereafter Cav) method can be expressed as:

$$\Phi_{Cav}(\Psi)=\Phi_{true}+\varepsilon_{Cav}(\Psi)$$

where $\varepsilon_{Cav}\left( \Psi\right)$ is the systematic bias function of the Cav method. Based on the physical characteristics of the method (excised segments, redundant pathways, residual conductance), we hypothesize the following bias structure, broadly opposite to that of OV:

**Early buffering (advanced** $\boldsymbol{\Psi}_{\boldsymbol{12}}$**).** In excised, debarked stem segments, intact redundant conduit networks are hypothesized to provide alternative water pathways under artificial centrifugal force, causing apparent embolism onset earlier than in the living state. This yields $\varepsilon_{Cav}(\Psi)$ > 0 (positive bias, over-detection), and Cav $\Psi_{12}$ shifts toward zero (to less negative potentials).

**Late residual conductance (delayed** $\boldsymbol{\Psi}_{\boldsymbol{88}}$**).** In excised segments, some conduits are hypothesized to maintain residual water flow even after cavitation (via pit membranes and non-vascular tissue), causing apparent conductance loss to remain below 100% at extreme negative pressures. This produces $\varepsilon_{Cav}(\Psi)$ < 0 (negative bias, under-detection), and Cav $\Psi_{88}$ shifts away from zero (to more negative potentials).

**Global stretching.** Because $\Psi_{12}$ moves toward zero while $\Psi_{88}$ moves away from zero, the $\Psi$-span of the Cav curve is substantially wider than that of the true curve—a “stretching” along the water-potential axis (Feng *et al.*, 2023).

1.4 Generalization to arbitrary method pairs

The above definitions instantiate the general framework for any two methods, Method A and Method B, whose bias functions satisfy the following empirically testable conditions. Let $\varepsilon_{A}(\Psi)$ and $\varepsilon_{B}(\Psi)$ denote their respective bias functions. The framework requires only that:

**(i) Opposite signs:** Over most of the domain, $\varepsilon_{A}(\Psi)$·$\varepsilon_{B}(\Psi)$ < 0;

**(ii) Boundary convergence:** As $\Psi$ → 0, $\varepsilon_{A}(\Psi)$ → 0 and $\varepsilon_{B}(\Psi)$ → 0; as $\Psi$ → −∞, $\varepsilon_{A}(\Psi)$ → 0 and $\varepsilon_{B}(\Psi)$ → 0;

**(iii) Mid-range dominance:** The maxima of ||$\varepsilon_{A}(\Psi)$|| and || $\varepsilon_{B}(\Psi)$|| occur near PLC ≈ 30–70%.

Examples of other method pairs satisfying these conditions include:

Pneumatic (Pne) vs. Cav: Pne exhibit early gas-discharge artifacts causing positive bias at high $\Psi$ (Guan *et al.*, 2021), while Cav exhibits the opposite early-buffering bias);

μCT vs. bench dehydration (BD): μCT overestimates resistance at early $\Psi$ via network-isolation bias (Wason *et al.*, 2021), while BD carries preparation-related biases of its own [e.g., rehydration-induced refilling generating artificially low PLC (TrifilÒ *et al.*, 2014)]; again producing opposite biases

1.5 Anatomy-dependent reversal of bias directions

It is critical to note that these bias directions are not universal constants; they vary with study, species, organ, anatomical context and reference method. In conifers, OV samples only the peripheral 0.15–0.20 mm of xylem (the youngest, most vulnerable tracheids), causing $\Psi_{12}$ to shift toward zero rather than away from it (Losso *et al.*, 2025). In ring-porous oaks, OV samples only the outer latewood, which can alter the direction and magnitude of bias (Pratt *et al.*, 2020). The framework presented here therefore treats bias direction as context-dependent rather than fixed by anatomy; the sign of $\varepsilon$ can reverse with study, species, organ, anatomical context and reference method. Dataset S2 contains both delayed and advanced OV responses within every anatomical category, so no fixed direction can be assigned by anatomical category alone.

2. Geometric analysis of apparent $\Psi_{50}$ convergence

2.1 General statement

Let $\Phi_{A}(\Psi)$ and $\Phi_{B}(\Psi)$ be continuous, strictly monotonic functions on $\Psi$ ∈ (−∞, 0], with range [0, 100], and define $D(\Psi)=\Phi_{A}(\Psi)-\Phi_{B}(\Psi)$. If $D(\Psi)$ has opposite signs near the hydrated and drought ends, continuity guarantees at least one intersection. Opposite-sign bias functions satisfying this endpoint ordering provide one sufficient configuration. A mid-range intersection additionally requires suitable relative bias magnitudes; conditions (i)–(iii) alone do not fix its coordinate.

2.2 Specialization to OV and Cav

The general framework is instantiated for OV (Method A) and Cav (Method B) by substituting $\Phi_{OV}(\Psi)$ and $\Phi_{Cav}(\Psi)$ from Section 1.2 and Section 1.3. The argument below is written in these specific terms for readability, but every step remains valid under the general substitutions.

2.3 Proof of existence (Intermediate Value Theorem)

Under the hypothesized bias configuration for OV (compression-type) and Cav (stretching-type)—i.e., assuming the empirical sign patterns described in Sections 1.2–1.3 hold—the following proof applies.

Define the difference function:

$$D(\Psi)=\Phi_{OV}(\Psi)-\Phi_{Cav}(\Psi)=\varepsilon_{OV}(\Psi)-\varepsilon_{Cav}(\Psi)$$

**Fully hydrated end (**$\Psi$ **→ 0, high water potential):** By condition (ii), $\varepsilon_{OV}(\Psi)$ → 0 and $\varepsilon_{Cav}(\Psi)$ → 0. However, in the neighbourhood of $\Psi$ ≈ 0, by the OV early‑suppression bias ($\varepsilon_{OV}(\Psi)$ < 0) and the Cav early‑buffering bias ($\varepsilon_{Cav}(\Psi)$ > 0), we have $\varepsilon_{OV}(\Psi) - \varepsilon_{Cav}(\Psi)$ < 0, i.e.$D(\Psi) < 0$.

**Extreme drought end (**$\Psi$ **→ −∞, low water potential):** By condition (ii), $\varepsilon_{OV}(\Psi)$ → 0 and $\varepsilon_{Cav}(\Psi)$ → 0. However, in sufficiently negative $\Psi$, by the OV late‑saturation bias ($\varepsilon_{OV}(\Psi)$ > 0) and the Cav late‑residual‑conductance bias ($\varepsilon_{Cav}(\Psi)$ < 0), we have $\varepsilon_{OV}(\Psi) - \varepsilon_{Cav}(\Psi)$ > 0, i.e. $D(\Psi) > 0$.

Because$\Phi_{OV}$ and $\Phi_{Cav}$are continuous, $D(\Psi)$ is continuous. By the Intermediate Value Theorem, there must exist at least one $\Psi^{*}$ such that $D(\Psi^{*}) = 0$; the two curves intersect.

2.4 Mid-range attraction as an approximate condition

Expand the difference function in the neighborhood of $\Psi_{50}$. By condition (iii), the bias functions attain maximal amplitude near the midpoint. If we approximate $\varepsilon_{OV}\left( \Psi\right)\approx- \varepsilon_{Cav}(\Psi)$ (near-antisymmetry), then:

$$D(\Psi₅₀) = \varepsilon_{OV}(\Psi₅₀) -\varepsilon_{Cav}(\Psi₅₀) \approx2\varepsilon_{OV}(\Psi₅₀)$$

This approximation holds provided the two biases are roughly mirror-images in sign and magnitude — a reasonable empirical approximation for typical compression–stretching pairs (e.g. OV vs. Cav) in diffuse-porous angiosperms, but not a universal framework.

Boundary condition (ii) ensures that as $\Psi$ approaches either extreme, the biases decay to zero, while condition (iii) ensures that their maximal amplitudes — and therefore the strongest cancellation — occur near the midpoint. However, the exact solution $\Psi^{*}$ is determined by the implicit equation $D(\Psi^{*}) = 0$, i.e. $\varepsilon_{OV}(\Psi^{*})$ = $\varepsilon_{Cav}( \Psi^{*})$*.* This equality can hold only if the non-zero values of the two biases exactly cancel at $\Psi$, not only under the near-antisymmetry approximation.

**Deterministic versus statistical levels.** For a given set of parameter values, the exact solution $\Psi^{*}$ is uniquely determined by the implicit equation $D(\Psi^{*}) = 0$ — that is, within this parameterization framework, the intersection is a deterministic function of the parameters. However, parameters estimated from empirical data carry uncertainty (standard errors of $\Psi_{12}$ and $\Psi_{88}$). Propagating this parameter uncertainty through the intersection formula yields a statistical confidence interval for the intersection coordinate.

Under the Feng et al. (2023) *Pinus halepensis* parameterization (Section 2.7), however, this coordinate is sensitive to parameter uncertainty. Bootstrap simulation (100,000 iterations, assuming independent normal$\Psi_{12}$/$\Psi_{88}$) yields a 95% confidence interval of 32–47%. This interval does not contain the 50% midpoint, indicating that the deviation from the midpoint is statistically robust under this specific parameterization. Yet the exact magnitude of this deviation is determined entirely by the relative compression/stretching strength of OV versus Cav, not by any underlying hydraulic truth.

2.5 The $\Psi_{50}$ sensitivity paradox

Sigmoidal functions have their maximum slope at the mid-range (around $\Psi_{50}$) and approach zero slope at both endpoints ($\Phi$ → 0% and 100%). This creates a diagnostic paradox for cross-method comparison: the very region that should most clearly reveal methodological differences is also the region where differently scaled curves are forced to coincide.

If two methods genuinely measured the same biological process — with identical bias structures — then at $\Psi_{50}$, where the curve is most sensitive to changes in $\Psi$, any disagreement between them would be most apparent, and their observed convergence at $\Psi_{50}$ would constitute a strong test of agreement.

Under the boundary and opposite-sign bias conditions stated in main text Section 2.2, the two method-specific curves are expected to intersect. A near-midpoint intersection is expected only when the opposing bias contributions are approximately balanced; it is not an algebraic necessity at the shared midpoint. The observed agreement at$\Psi_{50}$ therefore cannot, by itself, establish the absence of bias or validate biological equivalence. This is the central inferential point: $\Psi_{50}$agreement alone is insufficient for validation.

By contrast, tail thresholds can be more informative about differences in curve shape: differences at $\Psi_{12}$ and $\Psi_{88}$ are less prone to the specific near-midpoint cancellation described above and may therefore help reveal differences in the physical processes captured (embolism initiation vs. complete loss of conductivity). However, endpoint estimates can be uncertain because the curve flattens, and divergence at $\Psi_{12}$ and $\Psi_{88}$ is not consistent across all records. Tail thresholds therefore complement, rather than replace, full-curve comparisons and independent functional evidence. Reporting only $\Psi_{50}$can mask substantive differences encoded in the full curve shape. Method validity should therefore be evaluated using the full curve—including $\Psi_{12}$ and $\Psi_{88}$, their uncertainty, and independent evidence of hydraulic function.

In summary, the framework does not dismiss cross-method comparisons as uninformative; it clarifies what they can and cannot establish: $\Psi_{50}$ convergence alone is insufficient for validation; the full set of curve parameters must be examined; and independent anchors are required to break the circularity inherent in calibrating one biased method against another.

2.6 Parameterization details

2.6.1 Weibull parameterization for *Pinus halepensis*

As an illustrative example, conceptual Weibull curves are parameterized to match the qualitative pattern reported by Feng *et al.* (2023) for *Pinus halepensis* stems. Feng et al. reported $\Psi_{50}$, $\Psi_{12}$, $\Psi_{88}$ and slope (Table 1 in Feng et al. 2023), but did not publish the Weibull shape parameter $c$. The illustrative values below were back-calculated from their reported $\Psi$**_50_** and slope to reproduce the qualitative compression (OV) and stretching (Cav) patterns:

True curve:$b_{true}$ = 3.98 MPa, $c_{true}$ = 5.0

OV curve: $b_{OV}$ = 3.81 MPa, $c_{OV}$ = 9.0 (compression: steep slope, narrow $\Psi$‑span)

Cav curve: $b_{Cav}$ = 4.16 MPa, $c_{Cav}$ = 2.5 (stretching: shallow slope, wide $\Psi$‑span)

The OV shape parameter $c_{OV}$ = 9 reflects compression (steep slope, narrow $\Psi$‑span), while the Cav shape parameter $c_{Cav}$ = 2.5 reflects stretching (shallow slope, wide $\Psi$‑span). The true curve is intermediate ($c_{true}$ = 5.0). These $c$ values are illustrative; their precise magnitudes are less important than the qualitative asymmetry they embody.

2.6.2 Decompressed OV parameterization

When detection thresholds are lowered to recover fine-vein embolism, the OV shape parameter decreases from 9 towards the true value (~5), and the curve shifts rightward (towards zero, to less negative $\Psi$), away from the Cav anchor on the left (−4.16 MPa), while converging towards the true value (−3.98 MPa).

2.7 Parameter uncertainty and the intersection coordinate

For the calculations below, the measured outputs of both methods are expressed on the common percent-loss scale $\Phi\in[0, 100\%]$: $\Phi_{OV}(\Psi)$ carries OV’s native output (PEP, percent embolized pixels) mapped to this scale, and$\Phi_{Cav}(\Psi)$ carries Cav’s native output (PLC, percent loss of conductivity) on the same scale. This is a mathematical convention enabling intersection calculation across methods; it does not assert that PEP and PLC are biologically equivalent.

The intersection coordinate $\Psi^{*}$ derived from empirical parameter estimates is itself a random variable. Its statistical uncertainty must be propagated from the parameter estimation errors. This section provides an illustrative analysis using the *Pinus halepensis* parameters reported by Feng et al. (2023).

**Note:** *The Feng et al. (2023) parameters are used here as an illustrative example only. The framework’s validity is independent of this specific parameter set; it holds for any pair of curves with opposite biases satisfying conditions (i)–(iii) in S1.4.*

Feng et al. (2023) reported:

OV: $\Psi_{12}$ = −3.17 ± 0.12 MPa, $\Psi_{50}$ = −3.81 ± 0.14 MPa, $\Psi_{88}$ = −4.40 ± 0.12 MPa, slope = −60.32 ± 0.90 %/MPa

Cav: $\Psi_{12}$ = −2.14 ± 0.09 MPa, $\Psi_{50}$ = −4.16 ± 0.11 MPa, $\Psi_{88}$ = −6.25 ± 0.24 MPa, slope = −18.83 ± 1.32 %/MPa

2.7.1 Primary parameterization: two-point chord through $\Psi_{12}$ and $\Psi_{88}$

Because $\Psi_{12}$ and $\Psi_{88}$ are the statistically divergent endpoints that define the $\Psi$-span of each curve, they provide a mathematically unique linearization without invoking additional assumptions.

It is important to note that this two-point chord is a practical estimator of the intersection coordinate, not an assertion that the underlying Weibull curve is linear between $\Psi_{12}$ and $\Psi_{88}$ (it is not). The chord is the simplest geometric construction that can be computed directly from reported threshold parameters. Its intersection (39.2%) provides a first-order approximation of the true non-linear curve intersection; its primary purpose is to demonstrate that the intersection falls away from the 50% midpoint, not to claim exactitude.

OV slope: $m_{OV}$ ≈ (88 − 12) / (−4.40 + 3.17) ≈ −61.8 %/MPa

Cav slope: $m_{Cav}$ ≈ (88 − 12) / (−6.25 + 2.14) ≈ −18.5 %/Mpa

Linear equations:

$V_{OV}$ ≈ −61.8·$\Psi$ − 183.7

$V_{Cav}$ ≈ −18.5·$\Psi$ − 27.6

Intersection: $\Psi^{*}$ ≈ −3.61 MPa, $\Phi^{*}$ ≈ 39.2%.

**Note on slope:** The chord slope through $\Psi_{12}$ and $\Psi_{88}$ (−61.8, −18.5) differs from the slope value (−60.32, −18.83) reported in Feng et al. (2023, Table 1); the minor discrepancy reflects rounding of the threshold estimates to two decimal places.

This linear expression also reveals a broader implication: the intersection coordinate is determined jointly by the slopes and intercepts of the two curves, not by the numerical value of $\Psi_{50}$ itself. Cross-method comparison should therefore focus on curve-shape parameters, rather than on whether the midpoint converges alone.

Propagating the standard errors of the four $\Psi_{12}$/$\Psi_{88}$ thresholds (independent normal draws, 100,000 iterations) yield a 95% confidence interval of 32–47% (bootstrap) or 32–46% (delta method). The 50% midpoint falls outside this interval.

**Note on statistical independence:** The four thresholds are treated as independent across methods (OV vs. Cav measured on different samples). Within each method, $\Psi_{12}$ and $\Psi_{88}$ are functionally related through the shared Weibull fit; because Feng et al. (2023) did not report their covariance, the independence approximation used here provides a lower-bound estimate of uncertainty — the true interval would likely be wider if within-method correlations were accounted for.

The calculation proceeds as follows. Let the four threshold estimates ($\Psi_{12}$ and $\Psi_{88}$ of OV, $\Psi_{12}$ and $\Psi_{88}$ of Cav) be independent normal random variables with reported standard errors. The slopes and intercepts of the linearized lines are functions of these four variables. Using the delta method (first-order Taylor expansion), the variance of PLC* is:

$$Var({PLC}^{*}) \approx\Sigma_{i} (\partial{PLC}^{*}/\partial\theta_{i})^{2} \cdot Var(\theta_{i})$$

Evaluated at the Feng et al. (2023) point estimates, bootstrap simulation gives a 95% confidence interval of 32–47% (delta-method approximation: 32–46%), with the 50% midpoint falling outside this interval.

2.7.2 Sensitivity analysis: reported slope with $\Psi$_50_ anchor

As an alternative, the linearization can be anchored at the reported slope and $\Psi_{50}$ (Table 1 in Feng et al. 2023):

OV: $V_{OV}$ ≈ −60.32·$\Psi$ − 179.8

Cav: $V_{Cav}$ ≈ −18.83·$\Psi$ − 28.3

Intersection: $\Psi^{*}$ ≈ −3.65 MPa, $\Phi^{*}$ ≈ 40.4%.

Propagating the standard errors of $\Psi_{50}$ and slope for each method yields a wider 95% confidence interval of approximately 30–50% (bootstrap) or 31–50% (delta method), with the 50% midpoint at the upper boundary.

In summary, both parameterizations agree on the direction and approximate magnitude of the deviation from the 50% midpoint: the intersection lies in the 39–40% region, with 95% confidence intervals bounded between 30% and 50%. The exact coordinate is sensitive to parameter uncertainty and to the choice of linearization anchor — but this sensitivity itself supports the core framework: the intersection location is determined by relative bias magnitude, not by biological truth.

This uncertainty analysis demonstrates that the exact intersection coordinate is unresolvable from empirical data alone. The framework’s validity does not depend on this specific parameter set; it holds for any pair of curves with opposite biases satisfying conditions (i)–(iii) in Section 1.4.

**Relation to the original conclusion of Feng et al. (2023).** Feng et al. (2023) reported “no significant differences among methods in $\Psi_{50}$”(p > 0.05) via ANOVA comparison of $\Psi_{50}$ point estimates across OV, Cav and μCT. This conclusion is not in conflict with the intersection calculation above, because the two analyzes answer different statistical questions: Feng et al. asked whether the $\Psi_{50}$ point estimates of three independently fitted curves come from the same population; our calculation derives the mathematical intersection of two linearized curves with different slopes. Even if the $\Psi_{50}$point estimates are statistically indistinguishable, the curve slopes and endpoints ($\Psi_{12}$ and $\Psi_{88}$) remain significantly different — as Feng et al. explicitly reported for slope,$\Psi_{12}$ and $\Psi_{88}$— and it is these slope and endpoint differences that determine the exact intersection coordinate. Thus, “no significant difference in$\Psi_{50}$” and “intersection deviates from 50%” can hold simultaneously: the former is a statistical comparison of point estimates, the latter an algebraic consequence of curve geometry.

3. Statistical uncertainty in apparent $\Psi$_50_ convergence

3.1 Confidence interval overlap

Let the estimated $\Psi_{50}$ values and their standard errors for the two curves be $\hat{\Psi}_{50,A}\pm{SE}_{A}$ and $\hat{\Psi}_{50,B}\pm{SE}_{B}$. The 95% confidence intervals are:

$${CI}_{A} = [ \hat{\Psi}_{50,A} - 1.96\cdot{SE}_{A},\hat{\Psi}_{50,A} + 1.96\cdot{SE}_{A}]$$

$${CI}_{B} = [ \hat{\Psi}_{50,B} - 1.96\cdot{SE}_{B},\hat{\Psi}_{50,B} + 1.96\cdot{SE}_{B}]$$

When these intervals overlap, the $\Psi_{50}$ comparison is unresolved at the stated precision: sampling uncertainty is compatible with the observed difference, but overlap does not establish biological convergence, numerical equivalence or random overlap. Nonlinear Weibull fitting and parameter covariance must also be considered when propagating uncertainty. Full-curve comparisons and independent functional evidence are therefore required.

3.2 Interpretation of interval overlap

For example, the Feng et al. (2023) point estimates differ by 0.35 MPa ( $\hat{\Psi}_{50,OV} = -3.81 MPa$ versus $\hat{\Psi}_{50,cav} = -4.16 MPa$). Parameter uncertainty limits what can be inferred from this numerical proximity: it neither proves agreement nor identifies chance overlap between independent curves. The appropriate conclusion is that the comparison has finite precision and must be evaluated together with curve shape and independent evidence.

As an illustrative example, the *Pinus halepensis* parameters reported by Feng et al. (2023) yield an intersection near $\Phi$ ≈ 39–40% under two linearization (two-point chord through $\Psi_{12}$ and $\Psi_{88}$, or reported slope with $\Psi_{50}$ anchor). Propagating the reported standard errors gives approximate 95% intervals of 32–47% (primary) and 30–50% (sensitivity). These intervals describe uncertainty in the derived intersection under the stated independence and linearization assumptions; they do not establish method equivalence or its absence.

4. Directional displacement and the inferential status of cross-method calibration

4.1 Predicted versus observed behavior

The geometric argument generates a conditional prediction. If improved algorithms recover suppressed fine-vein events, the OV curve should decompress under the stated model: $\Psi_{12}$ shifts towards zero, $\Psi_{88}$ away from zero, and the $\Psi$-span expands (Hochberg et al., 2017; Section 2.6.2). The intersection with Cav may then move away from the midpoint. Such displacement would be consistent with the compression–stretching model, but would not by itself falsify Cav or prove that the convergence zone is an artifact; alternative anatomical and experimental explanations would remain.

Critical clarification: this directional-falsification argument (Fig. 1d; Section 2.4) is a theoretical prediction derived from the intersection theorem, not an empirical summary of published decompression experiments. The following paragraphs therefore distinguish documented literature facts from the prediction above.

Documented literature facts. Feng et al. (2023) reported that traditional OV ($\Psi_{50}$ = −3.81 MPa) differs from Cav (−4.16 MPa) and μCT (−4.20 MPa) in Pinus halepensis stems, with OV exhibiting a significantly steeper slope (−60.32 %/MPa vs. −18.83 %/MPa for Cav); however, their comparison used standard OV, Cav and μCT protocols and included no threshold-lowering experiment. Losso et al. (2025) demonstrated that, in three conifer species, OV samples only the peripheral 0.15–0.20 mm of xylem (the youngest, most vulnerable tracheids), causing optically measured vulnerability to systematically overestimate whole-stem vulnerability measured by flow centrifuge; this anatomical sampling bias explains why OV $\Psi_{50}$ is less negative than whole-stem hydraulic $\Psi_{50}$ in conifers. Neither study, nor any other published comparison to our knowledge (including Rimer et al., 2026), reports an algorithmic decompression experiment.

4.2 Historical origins and deconstruction of the cross-method calibration practice

The equivalence assumption did not emerge from a single paper but from a gradual conflation of three distinct empirical observations:

**Observation 1 (Brodribb *et al.*, 2017):** In stems of 13 conifer species and two short-vesselled angiosperms, OV-derived and cavitron-derived $\Psi_{50}$ values were strongly correlated (r^2^ = 0.93 across the conifers), and the two methods produced statistically similar $\Psi_{50}$; yet the curve slopes differed systematically (optical slopes were steeper in 14 of 16 species, r^2^ = 0.35 across methods), and one of the two angiosperms showed a significant $\Psi_{50}$ discrepancy. This was a multi-conifer correlation, not a universal equivalence.

**Observation 2 (Venturas *et al.*, 2019):** In *Populus trichocarpa* stems, $\Psi_{50}$ values from OV and Cav were statistically indistinguishable. This was a *single-species, single-organ* agreement, achieved under specific algorithmic settings.

**Observation 3 (Gauthey *et al.*, 2020):** In a multi-species comparison, $\Psi_{50}$ differences between OV, Cav, and μCT were non-significant in 6/7 species. This was interpreted as cross-method validation, but the $\Psi_{12}$ and $\Psi_{88}$ differences were significant in several species (see Gauthey et al., 2020, Figure S5)—evidence that the “agreement” was localized to the midpoint.

The field gradually generalized these limited observations into a default assumption: “If methods agree at $\Psi_{50}$, they are equivalent” (Brodribb et al., 2017; Venturas et al., 2019; Gauthey et al., 2020). Under the stated boundary and bias conditions, our geometric analysis shows why agreement at $\Psi_{50}$ need not indicate equivalence: intersecting curves with different bias functions can coincide near the midpoint without sharing the same full-curve shape. This is not a criticism of the original studies, which applied the best strategy available at the time; it is a recognition that midpoint agreement was generalized from limited, species-specific observations without explicitly testing alternative explanations based on method-specific bias functions—a test enabled by the framework developed here.

This generalized assumption underlies a long-standing inferential practice: treating Cav or μCT $\Psi_{50}$ as an external validation anchor for OV (e.g. Gauthey et al., 2020). But this practice harbours an untested premise — that the anchor method (Cav/μCT) carries zero bias or a bias known to be negligible.

The internal framework of the S1 negates this premise: Cav is hypothesised as a stretching-type biased method (Section 1.3), and the static cavity-geometry assumption of μCT carries its own network-isolation bias (Section 1.4). Therefore, within the S1 framework, no method can be presupposed as a “truth anchor”. All methods are measurement systems that impose systematic biases of different directions and magnitudes on the same true function $\Phi_{true}(\Psi)$.

Under this framework, the directional displacement after OV algorithmic improvement acquires a clear theoretical interpretation:

- When OV compression bias is reduced, its curve converges towards the true value $\Phi_{true}(\Psi)$;
- Under the stated compression–stretching model, Cav is hypothesized to lie on the opposite side of the truth (stretching bias), so an improvement in OV detection is predicted to displace the OV curve away from Cav in $\Psi$-space; this is a directional, testable prediction rather than a necessary outcome;
- Therefore, “OV improvement moves away from Cav” is not a falsification of Cav; it is a directional, testable prediction of the stated compression–stretching model, contingent on its assumptions;
- The above statement applies to the typical compression–stretching bias configuration in diffuse-porous angiosperms. When wood anatomy reverses the bias direction (as in conifers or ring-porous oaks; see Section 1.5), the displacement direction is predicted to reverse accordingly. Such a reversal is a testable prediction of anatomy-dependent bias, not validation by itself.

What it truly challenges are the theoretical premise of the “validate OV with Cav” practice — that practice implicitly assumes OV should converge towards Cav, whereas the Section 2 framework predicts it should move away (if Cav lies on the opposite side of the truth).

4.3 Extension to non-OV method pairs

The directional-displacement logic is not restricted to OV improvement. Consider any method pair (A, B) where Method A is modified to reduce its bias magnitude. If Method B is a true biological anchor, reducing Method A’s bias should pull the A curve towards B. If instead the A curve moves away from B, the convergence zone is revealed as a geometric property of the fitting framework, not evidence of biological correspondence. This generalization is critical because it allows the framework to be tested across the full landscape of method comparisons, not only the OV–Cav dyad.

Empirical support for this extension comes from non-OV pairs in the cross-method dataset (main text Section 3). Cav versus μCT in *Pinus halepensis*: the $\Psi_{50}$ difference was 0.04 MPa (non-significant), but the $\Psi_{12}$, $\Psi_{88}$, and slope differences were significant (P < 0.05; Feng et al., 2023). UAE versus flow-centrifuge in three conifer species: $\Psi_{50}$ differences were 0.10, −0.01, and 0.61 MPa (non-significant), with $\Psi_{12}$ and $\Psi_{88}$ differences significant in one species (*Pinus cembra*; Losso et al., 2025). Pne versus hydraulic measurements in *Schinus* and *Eucalyptus*: $\Psi_{50}$ differences were −0.2 and −0.6 MPa (Pereira et al., 2019); separately, the across-species slope correlation between Pne and hydraulic methods was weak (r² = 0.03; Pereira et al., 2016).

These cases share the signature of the geometric artifact: midpoint agreement accompanied by divergence in curve shape. The phenomenon is therefore not OV-specific but a general property of comparing curves with different bias functions. The OV case remains particularly severe because OV’s compression bias is anatomically amplified [especially in graminoid monocots (West *et al.*, 2024; Miranda *et al.*, 2026)], but the occurrence and location of an intersection depend on the bias functions of each method pair.

4.4 Physical fractures in method-equivalence hypotheses

4.4.1 Pixel equality vs. the fourth-power law

The first physical fracture concerns the weighting of embolic events. OV algorithms treat each embolized pixel as equally informative: the cumulative embolized area is divided by the total observed area to yield PEP. Yet hydraulic conductance in porous media scales with conduit diameter to the fourth power (Hagen–Poiseuille law). A single embolized vessel of 100 μm diameter reduces conductivity 16-fold more than a 50 μm vessel, but both register as identical pixel counts in OV. Venturas et al. (2019) noted this mismatch, yet most OV studies continue to report PEP without diameter weighting.

This pixel-equality assumption is most severely violated in ring-porous species. Pratt et al. (2020) showed that in *Quercus douglasii*, OV samples only the outer latewood (~0.4 cm²), where abundant vasicentric tracheids embolize early but contribute minimally to whole-stem conductivity. The large earlywood vessels that dominate stem hydraulic conductance are entirely outside the optical field of view. Consequently, OV assumes each visible embolism event impairs conductivity equally—an assumption that is invalid when a single unobserved earlywood vessel embolism would dwarf the hydraulic impact of dozens of observed latewood events.

4.4.2 Network topology and pit-membrane microstructure

A second fracture arises from network topology. Wason et al. (2021) used high-resolution μCT and flow simulation in grapevine to demonstrate that three-dimensional xylem network organization imparts additional resistance to embolism spread beyond single pit-membrane air-seeding thresholds. Simulated network $\Psi_{50}$ was 0.66 MPa more negative than mean single-vessel air-seeding pressure because embolism must cross multiple pit membranes in series. Early embolism events in isolated vessel groups may be contained by pit-membrane resistance and have minimal impact on whole-stem conductivity. μCT—which counts embolized conduits—systematically overestimates resistance relative to hydraulic standards for this reason. OV, which also counts events (via pixel brightening), inherits the same overestimation bias when event frequency is treated as proportional to conductivity loss.

Kaack et al. (2021) provided the micro-mechanistic foundation for this divergence. Across 31 angiosperm species, pit-membrane thickness was strongly correlated with embolism resistance via pore-constriction size (logarithmic regression, R^2^ = 0.57 across 31 species, TPM_centre_ vs. $\Psi_{50}$). Thicker membranes mean more microfibril layers, smaller narrowest constrictions, and higher resistance. This explains why OV detection of peripheral young xylem (with thinner pit membranes and larger constrictions) systematically overestimates whole-organ vulnerability in conifers (Losso et al., 2025) and in any species where the optically accessible tissue is not hydraulically representative of the whole.

Together, these fractures—pixel equality vs. diameter⁴, network containment of early events, and pit-membrane microstructure—render PEP = PLC not realizable as a general relationship. It may hold approximately in some diffuse-porous species where vessel diameter distributions are narrow and the optical field is hydraulically representative, but it cannot be generalized.

4.4.3 Vein hierarchy and outside-xylem conductance

Even if PEP perfectly captured embolized xylem area with correct diameter weighting and full network topology, a third fracture remains: the hydraulic conductance of a leaf is not determined by xylem alone. Scoffoni et al. (2017) demonstrated that outside-xylem conductance ($K_{\mathrm{ox}}$)—the pathway through bundle-sheath cells, mesophyll, and epidermis—is the dominant driver of leaf hydraulic decline during dehydration. Using μCT imaging, hydraulic measurements, and coupled modelling (K_LEAF_ + MOFLO 2.0), they showed that at −0.5 MPa, simulated declines in cell-membrane hydraulic permeability (80% reduction) and cell-to-cell liquid connectivity (due to cell shrinkage) were sufficient to explain observed *K*_leaf_ reductions. Xylem embolism, even when visible in μCT, contributed minimally to whole-leaf hydraulic dysfunction.

The implications for OV are severe. Because OV quantifies embolism in leaf veins but is entirely blind to $K_{\mathrm{ox}}$, it captures only a secondary driver of leaf water transport decline. Peters et al. (2025) found that OV leaf vulnerability curves were extremely steep (slope = 119 ± 27) compared to stem hydraulic curves (32 ± 1), consistent with the “compression” bias described in Section 1.2 and with the fact that optical measurement captures only xylem embolism while hydraulic methods integrate extra-xylary conductance loss and conduit collapse. When PEP is treated as equivalent to PLC, the anatomical and physiological blindness to $K_{\mathrm{ox}}$ constitutes a systematic conceptual limitation: the method measures one biological process (air–liquid interface formation in veins) but claims to represent another (whole-leaf hydraulic conductance loss).

4.4.4 Pre-existing embolism and spurious vulnerability patterns

A final fracture concerns initial conditions rather than measurement physics. Rimer et al. (2026) demonstrated that pre-existing embolism in field-grown Populus reversed the apparent leaf-versus-stem vulnerability-segmentation direction: when native embolism was unaccounted for, leaves appeared more resistant than stems; once pre-existing embolism was considered, the true pattern reversed. Unaccounted native embolism can therefore generate spurious biological conclusions independent of any method-specific bias—a confound that extends to the decompression problem addressed in Fig. 1d, since any recovery of early embolism events also redefines the baseline against which native embolism must be estimated.

4.4.5 The acoustic-emission equivalence hypothesis

The fracture logic extends beyond the optical method. The equivalence hypothesis AE = PLC assumes that cumulative acoustic-emission events are proportional to percentage loss of conductivity, but the assumption ignores three constraints. First, acoustic events are not exclusive to xylem embolism: conduit collapse, tissue damage, and cavitation in non-conductive tissues can all generate signals (Cochard *et al.*, 2013; Losso *et al.*, 2025). Second, the relationship between event count and conductivity loss is not fixed—a single large-vessel embolism has a disproportionate hydraulic impact compared with multiple small-vessel events, yet all register as single acoustic events (Manoharan & Pammenter, 2005). Third, an acoustic-emission record integrates signals over centimetre scales and cannot attribute individual events to specific conduits or tissues, so hydraulically important embolism cannot be distinguished from events in minor veins or non-conductive tissues (Losso *et al.*, 2025). These constraints render AE = PLC not realizable as a general relationship, just as the optical–hydraulic equivalence is not (Sections 4.4.1–4.4.3).

4.4.6 The commensurability problem

The optical–hydraulic equivalence hypothesis is not merely an empirical overgeneralization; it presupposes a commensurability that the physiological boundary conditions of the two methods do not support. PEP is a structural variable: it quantifies the spatial extent of air–liquid interfaces in a two-dimensional optical projection of leaf veins. It is measured in intact, transpiring, photosynthesizing leaves under dynamic water-potential change. PLC is a functional variable: it quantifies the reduction in water conductance through an excised organ under an applied pressure head. It requires destructive sampling, artificial flow, and static equilibrium. These variables are defined by different boundary conditions (main text Tables 1 and 2; SI Sections 1.2–1.3), distorted by different systematic biases (main text Section 2.2; SI Sections 1.2–1.3), and sample different biological processes (xylem cavitation vs. whole-organ hydraulic conductance including $K_{\mathrm{ox}}$).

To treat PEP and PLC as alternative estimates of the same underlying “true” vulnerability is to ignore their ontological distinctness. PEP and PLC may both correlate with drought stress, but their divergence in specific anatomical contexts (ring-porous oaks, conifers, $K_{\mathrm{ox}}$-dominated leaves) is biologically critical and methodologically irreconcilable.

**4.5 Reinterpreting existing evidence through the functional lens**

Several existing studies, originally framed as method comparisons or physiological investigations, can be reinterpreted as supporting the same-region water-mass-balance screen.

**Hochberg *et al.* (2017): embolism–stomatal closure sequencing.** The observation that stomatal closure precedes embolism by days challenges the traditional assumption that embolism drives stomatal closure. This sequencing does not test the screen directly, but it illustrates why functional validation matters: the vulnerability curve’s value lies not in its $\Psi_{50}$ magnitude, but in its ability to predict where embolism falls within the drought-response timeline. If a method correctly predicts that stomatal closure occurs at -1.5 MPa and embolism onset at -2.0 MPa, this is functional evidence independent of whether its $\Psi_{50}$ matches Cav’s; it is not, by itself, sufficient validation.

**Brodribb *et al.* (2021): embolism–tissue death causation.** In an ABA-deficient tomato mutant (*sit flc*) that cannot close stomata, Brodribb et al. showed that OV-detected cavitation events in leaf veins were causally linked to downstream tissue death (Fv/Fm < 0.4, irreversible within 30 min, necrotic at 24 h). This is direct evidence that the optical signal tracks biologically consequential events. The causal chain—embolism$\to$accelerated leaf shrinkage$\to$irreversible photosystem damage—validates PEP as a phenomenological variable tracking real hydraulic failure, even if its absolute $\Psi_{50}$ value carries method-specific bias. However, this causal linkage does not establish quantitative conservation: the same study did not measure cumulative water loss, so whether PEP maintains a significantly positive slope against $\Delta W_{\Omega}$ remains untested.

**Peters and Choat (2025): cross-organ coordination as a functional test.** Peters et al. tested the hydraulic vulnerability segmentation hypothesis (HVSH) across 12 Australian species by measuring leaf OV and stem hydraulic vulnerability on the same individual trees. They found no support for HVSH in 10/12 species (leaf and stem $\Psi_{50}$ statistically similar), but two semi-arid *Eucalyptus* species showed reverse segmentation (leaves more resistant than stems). From a functional validation perspective, the key question is not whether leaf PEP equals stem PLC, but whether the leaf–stem vulnerability coordination pattern predicts whole-plant gas-exchange decline during drought. If reverse segmentation in *E. salubris* is associated with maintained carbon uptake at stem water potentials that would collapse a conventionally segmented species, the pattern is validated functionally. This remains a hypothesis; direct tests of functional coupling during drought are still lacking.

5. Implications for algorithm validation

The arguments in Sections 2–4 provide direct support for the physical-conservation validation framework presented in Section 2.5.6 of the main text:

- The structural constraints on cross-method calibration (Section 4.2) mean that OV algorithm accuracy cannot be validated by numerical $\Psi$_50_ comparison with other methods;
- A significantly positive slope of PEP against cumulative water loss $\Delta W_{\Omega}$ after embolism initiation (main text Section 2.5.6) offers a falsifiable minimum threshold that does not depend on external anchors;
- After passing the screen, quantitative comparison of coupling strength across algorithms or methods discriminates response efficiency, not an approximation to “truth” (worked example in a companion paper by Wang et al. (2026), concurrently posted on bioRxiv).

Thus, the Notes S1 framework and the physical-conservation criterion of the main text together constitute a dual-layer validation system: S1 deconstructs the possibility of cross-method calibration at the level of inference, while that criterion provides an empirically falsifiable minimum threshold of internal physical consistency at the method level. Neither alone is sufficient; both are necessary.

5.1 Physical-conservation screening in a closed system

The screening criterion (main text Section 2.5.6) is implemented most stringently under controlled progressive dehydration of uprooted, root-wrapped plants, where the external supply term is assumed to vanish and ${dW_{\Omega}}/{dt}=-E_{\Omega}$. After embolism initiation, PEP is expected to increase with cumulative water loss $\Delta W_{\Omega}=\int E_{\Omega}\text{ }dt$, represented by $\Phi=\bar{C}\cdot\Delta W_{\Omega}+b$. $\bar{C}$ ≈ 0 or $\bar{C}$ < 0 is diagnostic: control-volume mismatch, residual supply, refilling, plateau placement and detection sensitivity must be evaluated before the algorithm can be rejected within the stated model.

Three logical requirements define whether a method can implement this screen. First, the method must yield a quantitative embolism percentage (a net-state proportion), not merely event counts. Second, if refilling is claimed, the measurement must resolve both darkening and brightening directions. Third, embolism and an independent functional index must be measurable synchronously from the same tissue region; the functional index need not be gas exchange—sap flow, leaf water potential dynamics, or chlorophyll fluorescence can serve, provided they track live physiological decline. On current implementations, only OV satisfies all three requirements; this is a statement about present instrumentation, not intrinsic method capability. μCT is excluded only contingently—by radiation dose and temporal resolution—and could in principle be screened once synchronized functional readouts accompany imaging. UAE, by contrast, cannot satisfy the first requirement as currently defined, because acoustic event counts do not constitute a quantitative net-state embolism percentage and cannot register refilling.

This screening is complementary to temporal-coupling validation (main text Section 2.5.7), not subordinate to it: physical-conservation screening eliminates internally inconsistent algorithms, whereas temporal-coupling analysis, where applicable, tests correspondence with live physiological decline.

**5.2 A stratification protocol for future meta-analyzes**

Current meta-analyzes in plant hydraulics (Choat *et al.*, 2012; Ziegler *et al.*, 2023) pool $\Psi_{50}$ values across methods, implicitly assuming inter-convertibility. The conditional framework developed below (Sections 5.3-5.4) shows that this practice is valid only when its physical conditions are satisfied for every record included. We recommend the following protocol.

- **Stratify by method**: report separate effect sizes for OV, BD, Cav, μCT, Pne, AI, and UAE.
- **Stratify by organ**: do not pool leaf and stem vulnerability curves; they differ in *K*_OX_ contribution and conduit architecture.
- **Stratify by anatomy**: report separate analyzes for diffuse-porous, ring-porous, and conifer species, because the bias function ε is anatomy-dependent.
- **Report tier compliance**: for each included record, state whether the co-registration, representativeness, and fidelity conditions (defined in Section 5.4) are satisfied; flag, rather than exclude, records failing any condition, to enable sensitivity analyzes.
- **Report validation mode**: state whether each study relied on curve comparison, physical-conservation screening, or temporal-coupling validation. Studies using the latter two modes directly test functional relevance and should be weighted more heavily in predictive models; curve-comparison results should be flagged “geometric-artifact risk: high”.
- **Report curve slope**: all method-comparison studies should report curve slope (S or S_app_) alongside $\Psi_{12}$ and $\Psi_{88}$ alongside $\Psi_{50}$, because S_app_ differed between methods in 96.3% (26/27) of method-pair comparisons (main text Section 3). These are non-zero estimated differences, not new statistical tests of slope significance. Without slope data, the “middle agreement, ends divergence” pattern cannot be fully assessed.
  5.3 A six-dimensional boundary-condition matrix

Cross-method comparison in plant hydraulics is not merely a statistical problem; it is fundamentally constrained by the physical boundaries of each measurement technique. The four-dimensional classification and bias profiles of the main text (Tables 1 and 2) summarize what each method measures; the matrix below specifies the boundary conditions that make comparison non-trivial—spatial resolution, temporal resolution, organ coverage, hydraulic weighting, and sample preparation (Tables S1–S5)—and adds a sixth dimension assessing each method’s suitability for implementing functional validation (Table S6; main text Section 2.5.2).

Interpretation. The score in Table S6 asks whether a method’s output can answer the question “Does the measured signal track the timing and magnitude of physiological decline in a living plant?” It applies the same definitional requirements as main text Section 2.5.2, with an additional weighting for output adequacy: a functional-validation platform must deliver a quantitative, bidirectionally resolved embolism percentage, not merely an event count. UAE illustrates why these weighting matters: it meets all four logistical conditions (*in vivo*, continuous, non-destructive, high-throughput) yet scores 3/5 because its output cannot register refilling and cannot attribute acoustic events to specific conduits (Losso *et al*., 2025). The scores rank platform suitability, not measurement accuracy; the lower-scoring methods remain valuable for *ex vivo* structural characterization and for calibrating the physical parameters of hydraulic models. These scores reflect current implementations, not the intrinsic capability of each method: any method coupling a quantitative, bidirectionally resolved embolism percentage with synchronized functional readouts can, in principle, implement functional validation.

5.4 Validation decision logic

Based on the six-dimensional matrix (Section 5.3) and the three-tier conditional framework (Section 3 of the main text), we propose the following decision tree. Terminal nodes now explicitly distinguish between the legacy “curve-comparison mode” (discouraged) and the recommended “functional synchrony validation mode”. Cross-method comparison is physically valid only when three conditions are satisfied: co-registration (Tier 1): the optical field and the functional measurement are mapped to the same tissue region; representativeness (Tier 2): the sampled tissue is hydraulically representative, with *K*_OX_ stable and accounted for; and fidelity (Tier 3): the algorithm does not systematically suppress or inflate embolism signals. If any tier fails, the comparison should be reported with caveats or rejected. For validation, researchers should default to physical-consistency screening, followed where applicable by synchrony-coupling validation; curve-comparison mode should be abandoned.

The same-region water-mass-balance screen defines an experimental programme: *in vivo* studies that synchronously track decompressed OV-derived PEP, gas exchange, and stem/leaf water potential, testing whether 100 − PEP couples with physiological decline more accurately than traditional PEP curves.

**References:**

**Brodersen CR, McElrone AJ, Choat B, Matthews MA, Shackel KA. 2010.** The Dynamics of Embolism Repair in Xylem: In Vivo Visualizations Using High-Resolution Computed Tomography      *Plant Physiology* **154**(3): 1088–1095.

**Brodribb T, Brodersen CR, Carriqui M, Tonet V, Rodriguez Dominguez C, McAdam S. 2021.** Linking xylem network failure with leaf tissue death. *New Phytologist* **232**(1): 68–79.

**Brodribb TJ, Carriqui M, Delzon S, Lucani C. 2017.** Optical Measurement of Stem Xylem Vulnerability  *Plant Physiology* **174**(4): 2054–2061.

**Choat B, Brodersen CR, McElrone AJ. 2015.** Synchrotron X-ray microtomography of xylem embolism in Sequoia sempervirens saplings during cycles of drought and recovery. *New Phytologist* **205**(3): 1095–1105.

**Choat B, Jansen S, Brodribb TJ, Cochard H, Delzon S, Bhaskar R, Bucci SJ, Feild TS, Gleason SM, Hacke UG, et al. 2012.** Global convergence in the vulnerability of forests to drought. *Nature* **491**(7426): 752–755.

**Cochard H, Badel E, Herbette S, Delzon S, Choat B, Jansen S. 2013.** Methods for measuring plant vulnerability to cavitation: a critical review. *Journal of Experimental Botany* **64**(15): 4779–4791.

**Feng F, Wagner Y, Klein T, Hochberg U. 2023.** Xylem resistance to cavitation increases during summer in Pinus halepensis. *Plant, Cell & Environment* **46**(6): 1849–1859.

**Gauthey A, Peters JMR, Carins-Murphy MR, Rodriguez-Dominguez CM, Li X, Delzon S, King A, López R, Medlyn BE, Tissue DT, et al. 2020.** Visual and hydraulic techniques produce similar estimates of cavitation resistance in woody species. *New Phytologist* **228**(3): 884–897.

**Giese M, Ziegler Y, Ruehr N. 2024.** CaviTools: Automated processing of xylem cavitation and optical dendrometry image sequences.

**Guan X, Pereira L, McAdam SAM, Cao K-F, Jansen S. 2021.** No gas source, no problem: Proximity to pre-existing embolism and segmentation affect embolism spreading in angiosperm xylem by gas diffusion. *Plant, Cell & Environment* **44**(5): 1329–1345.

**Hochberg U, Windt CW, Ponomarenko A, Zhang Y-J, Gersony J, Rockwell FE, Holbrook NM. 2017.** Stomatal Closure, Basal Leaf Embolism, and Shedding Protect the Hydraulic Integrity of Grape Stems  *Plant Physiology* **174**(2): 764–775.

**Kaack L, Weber M, Isasa E, Karimi Z, Li S, Pereira L, Trabi CL, Zhang Y, Schenk HJ, Schuldt B, et al. 2021.** Pore constrictions in intervessel pit membranes provide a mechanistic explanation for xylem embolism resistance in angiosperms. *New Phytologist* **230**(5): 1829–1843.

**Losso A, Feng F, Beikircher B, Mayr S. 2025.** Optical observations of embolism in three conifers overestimate the vulnerability of stem xylem to hydraulic dysfunction. *Journal of Experimental Botany* **76**(10): 2864–2873.

**Manoharan P, Pammenter W. 2005.** Comparison between ultrasonic acoustic emission (UAE) and hydraulically measured loss of hydraulic conductance in Eucalyptus spp. clone GU210. *Journal of science of the University of Kelaniya Sri Lanka* **2**: 85–104.

**Miranda MT, Pereira L, Pires GS, Guan X, Silva LM, Kreinert S, Machado EC, Jansen S, Ribeiro RV. 2026.** Xylem sap residue in cut-open conduits can affect gas discharge in pneumatic experiments. *Tree Physiology* **46**(13): 70–80.

**Neufeld HS, Grantz DA, Meinzer FC, Goldstein G, Crisosto GM, Crisosto C. 1992.** Genotypic Variability in Vulnerability of Leaf Xylem to Cavitation in Water-Stressed and Well-Irrigated Sugarcane. *Plant Physiology* **100**(2): 1020–1028.

**Peters JMR, Choat B. 2025.** Out on a Limb: Testing the Hydraulic Vulnerability Segmentation Hypothesis in Trees Across Multiple Ecosystems. *Plant, Cell & Environment* **48**(3): 2162–2177.

**Petruzzellis F, Pagliarani C, Savi T, Losso A, Cavalletto S, Tromba G, Dullin C, Bär A, Ganthaler A, Miotto A, et al. 2018.** The pitfalls of in vivo imaging techniques: evidence for cellular damage caused by synchrotron X-ray computed micro-tomography. *New Phytologist* **220**(1): 104–110.

**Pratt RB, Castro V, Fickle JC, Jacobsen AL. 2020.** Embolism resistance of different aged stems of a California oak species (Quercus douglasii): optical and microCT methods differ from the benchtop-dehydration standard. *Tree Physiology* **40**(1): 5–18.

**TrifilÒ P, Raimondo F, Lo Gullo MA, Barbera PM, Salleo S, Nardini A. 2014.** Relax and refill: xylem rehydration prior to hydraulic measurements favours embolism repair in stems and generates artificially low PLC values. *Plant, Cell & Environment* **37**(11): 2491–2499.

**Venturas MD, Pratt RB, Jacobsen AL, Castro V, Fickle JC, Hacke UG. 2019.** Direct comparison of four methods to construct xylem vulnerability curves: Differences among techniques are linked to vessel network characteristics. *Plant, Cell & Environment* **42**(8): 2422–2436.

**Wason J, Bouda M, Lee EF, McElrone AJ, Phillips RJ, Shackel KA, Matthews MA, Brodersen C. 2021.** Xylem network connectivity and embolism spread in grapevine(Vitis vinifera L.). *Plant Physiology* **186**(1): 373–387.

**West AG, Atkins K, van Blerk JJ, Skelton RP. 2024.** Assessing vulnerability to embolism and hydraulic safety margins in reed-like Restionaceae. *Plant Biology* **26**(4): 633–646.

**Ziegler C, Levionnois S, Bonal D, Heuret P, Stahl C, Coste S. 2023.** Large leaf hydraulic safety margins limit the risk of drought-induced leaf hydraulic dysfunction in Neotropical rainforest canopy tree species. *Functional Ecology* **37**(6): 1717–1731.

**Fig. S1** Method divergence at $\Psi_{12}$ and $\Psi_{88}$ in cross-method comparisons. **(a)** Absolute $\Psi_{12}$ divergence for all 27 records with available $\Psi_{12}$ data. **(b)** Absolute $\Psi_{88}$ divergence for all 44 records with available $\Psi_{88}$ data. In both panels, individual records are sorted by anatomical type and then by $|\Delta\Psi|$ in ascending order within each type. Marker colours denote wood anatomy: green, diffuse-porous angiosperms (D); orange, ring-porous angiosperms (R); purple, conifers (C); red, graminoid monocots (G). In both panels, circles and squares denote significant (P < 0.05) and non-significant $\Psi_{50}$ differences, respectively, as reported in the source studies. Thus, marker shapes indicate whether the same record showed significant $\Psi_{50}$ divergence; they do not encode whether the displayed $\Psi_{12}$ and $\Psi_{88}$ difference itself was statistically tested or significant. Marker edges are black. Median divergence was 0.62 MPa for $\Psi_{12}$ (n = 27) and 0.72 MPa for $\Psi_{88}$ (n = 44), compared with 0.54 MPa for $\Psi_{50}$ (n = 68; see main-text Fig. 3a). The full cross-method dataset comprised 68 same-species, same-organ method-pair records; only records with available $\Psi_{12}$ and $\Psi_{88}$ values are shown in (a) and (b), respectively. Record-level values are provided in Dataset S1. Fig. S1 provides the record-level distributions underlying the midpoint-minimum pattern shown in main-text Fig. 3a.

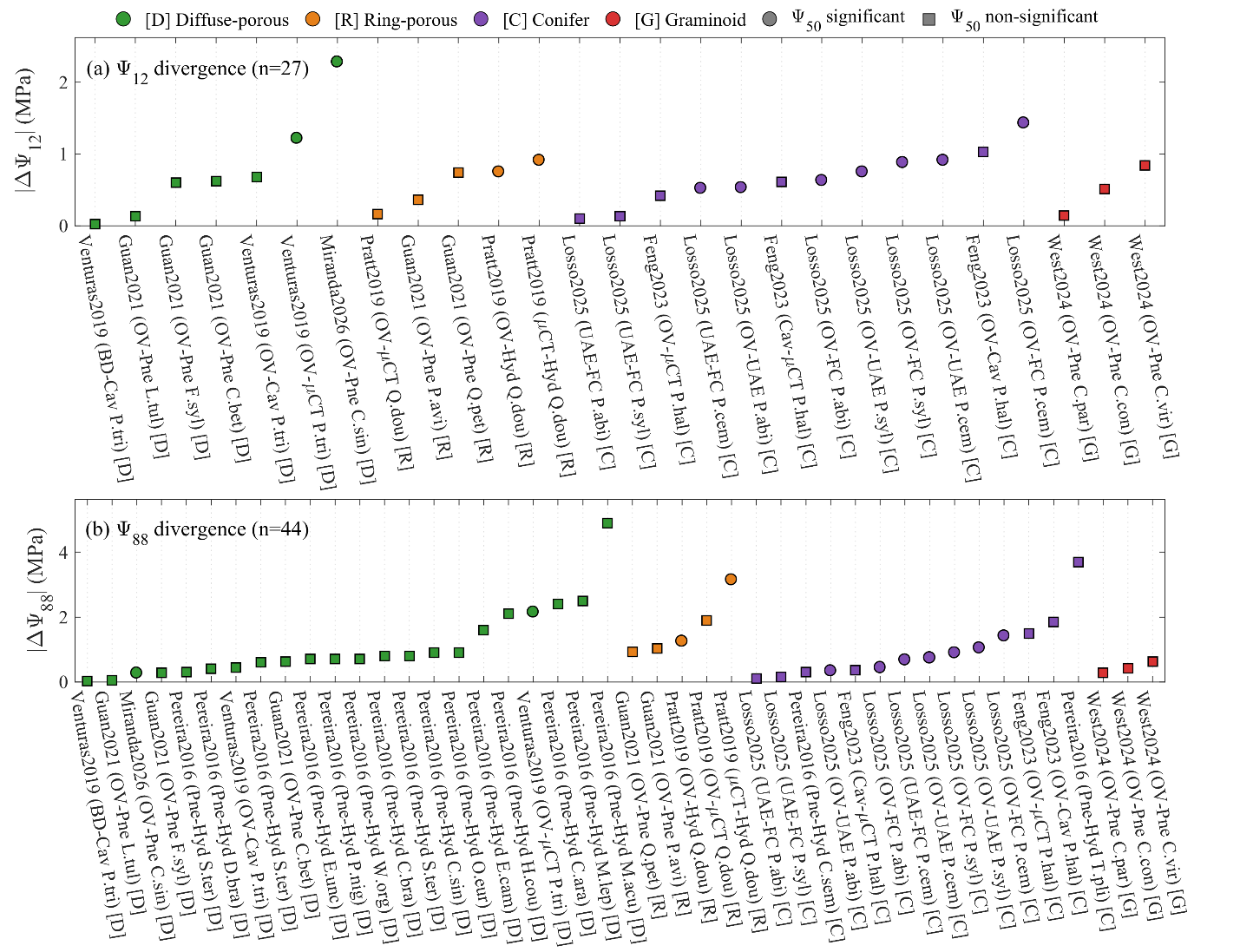

**Fig. S2 Optical vulnerability (OV)-specific cross-method disagreement.** All panels are restricted to same-species, same-organ comparisons in which Method A = OV (n = 21). **(a)** Absolute method differences at $\Psi_{12}$, $\Psi_{50}$, $\Psi_{88}$ (n = 21 for each parameter). Box plots show medians (horizontal lines), interquartile ranges (boxes) and 1.5 × IQR whiskers; individual records are jittered. Compact letter displays are based on pairwise Mann–Whitney U tests, unadjusted; groups sharing the same letter are not significantly different. The Kruskal–Wallis test was not significant (P = 0.22). Median absolute differences were 0.68 MPa for $\Psi_{12}$, 0.50 MPa for $\Psi_{50}$ and 0.74 MPa for $\Psi_{88}$. Thus, the median $\Psi_{50}$ difference was approximately 26% smaller than the median $\Psi_{12}$ difference and 32% smaller than the median $\Psi_{88}$ difference, consistent with the midpoint-minimum pattern observed in the full cross-method dataset. **(b)** Distribution of absolute apparent-slope differences between OV and the reference method ($\left| \Delta S_{app} \right|$, log scale; n = 21; median = 20.7% MPa^-1^). Reported slopes were used when available; otherwise,$S_{app} = 76\%/|\Psi_{88} - \Psi_{12}|$ was calculated. For the two Pratt et al. (2019) records, $S_{app} = 65\%/|\Psi_{75} - \Psi_{10}|$ was calculated using the reported thresholds. All 21 records showed a non-zero estimated apparent-slope difference; this does not imply statistically significant slope differences. **(c)** Relative apparent-slope divergence versus relative $\Psi_{50}$ divergence (n = 21). Relative differences were calculated as $100|a - b|/|(a + b)/2|$, where a and b are the paired method-specific estimates for the same parameter. The dashed line denotes the 1:1 relationship. Relative apparent-slope divergence exceeded relative $\Psi_{50}$ divergence in 14 of 21 records (66.7%). Among the 12 records with non-significant $\Psi_{50}$ divergence, 11 (91.7%) showed the same pattern. **(d)** Directional $\Psi_{12}$ differences calculated as OV − reference. Negative values indicate delayed OV detection during dehydration (more negative $\Psi_{12}$, away from zero), whereas positive values indicate earlier detection (towards zero); 10 records were negative and 11 were positive. **(e)** Absolute $\Psi_{50}$ differences for all 21 records, sorted by anatomical type and then by magnitude within each type. Marker colours denote wood anatomy: green, diffuse-porous angiosperms (D); orange, ring-porous angiosperms (R); purple, conifers (C); red, graminoid monocots (G). Across all panels, circles and squares denote significant (P < 0.05) and non-significant $\Psi_{50}$ differences, respectively, as reported in the source studies. Marker shapes always refer to $\Psi_{50}$, including for points displaying $\Psi_{12}$, $\Psi_{88}$ or $S_{app}$; they do not encode threshold-specific significance for $\Psi_{12}$ or $\Psi_{88}$, or significance tests for $S_{app}$. Marker edges are black.

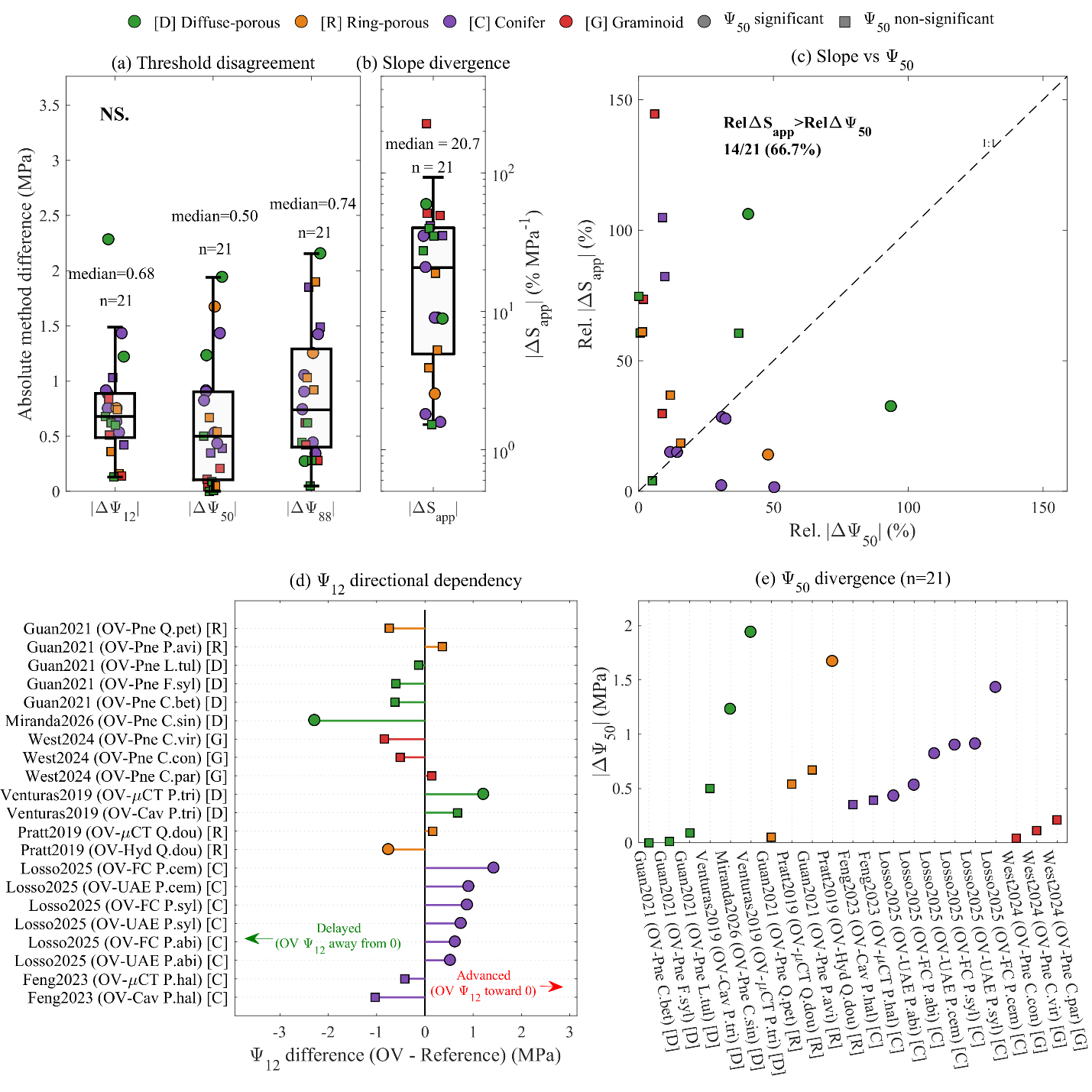

**Table S1 Dimension 1: Spatial resolution**

| Method | Spatial resolution | Sampling depth | Implication for comparison |
| --- | --- | --- | --- |
| OV | 1–50 µm/pixel  (objective- and FOV-dependent) | Surface; ~0.2 mm (leaf-thickness-limited) | Cannot resolve deep-vein embolism; misses peripheral tissue in thick organs |
| μCT | 1–10 µm/voxel | Full 3D organ | Resolves individual conduits; applicable to excised or *in vivo* samples, but *in vivo* use is limited by radiation-dose constraints (Petruzzellis *et al.*, 2018) |
| Cav | Bulk conductance | Entire segment | Measures aggregate flow; cannot localize embolism spatially |
| Pne | Not applicable (bulk air-flow from entire branch) | Entire branch segment/ Whole enclosed leaf area | Detects integrated air discharge; conflates embolism with tissue damage |
| BD | Bulk conductance | Entire segment | Gold standard for *ex vivo* conductance but invasive and low-throughput |
| UAE | No spatial localization | Whole organ or segment | Event counts only; cannot distinguish embolism in hydraulically important conduits from minor veins or non-conductive tissue |
| AI | Bulk conductance | Entire segment | Measures aggregate air-seeding threshold; cannot localize embolism spatially |

**Table S2 Dimension 2: Temporal resolution**

| Method | Temporal resolution | Measurement duration | Implication for comparison |
| --- | --- | --- | --- |
| OV | Seconds (≥10 s frame intervals) | Continuous during dehydration | Captures dynamic embolism spread; vulnerable to drying-rate artifacts |
| μCT | Hours to days | Limited time-series (short-duration snapshots under radiation-dose constraints) | Can track temporal progression only in short-duration snapshots; radiation-dose constraints, limited temporal throughput, and lack of field portability prevent continuous, days-long monitoring |
| Cav | Minutes per pressure step | Stepwise centrifugation | Artificial time-compression; no transpiration dynamics |
| Pne | Minutes per measurement | Repeated discrete measurements (curve assembled over hours) | Fast and automated, but pointwise; conflates embolism with other air-entry pathways |
| BD | Days to weeks (one dehydrated sample per curve point) | Stepwise bench dehydration | Natural dehydration rate but invasive and slow |
| UAE | Seconds | Continuous | Real-time event detection; no spatial information |
| AI | Minutes per pressure step | Stepwise gas injection | Artificial time-compression; no transpiration dynamics |

**Table S3 Dimension 3: Organ coverage**

| Method | Organ coverage | Vascular domain | Implication for comparison |
| --- | --- | --- | --- |
| OV | Partial — leaf, stem or root (optical access required) | Xylem + associated parenchyma | May miss major veins or non-photosynthetic tissue |
| μCT | Root, stem or leaf (whole organ or segment; size- and density-limited | Xylem only (if segmented) | Can isolate xylem but loses physiological context |
| Cav | Whole stem segment | All conductive conduits | Measures bulk conductance; cannot distinguish vein orders |
| Pne | Whole leaf or stem | All air-filled spaces | Conflates xylem embolism with intercellular air spaces |
| BD | Whole organ or segment | All conductive pathways | Measures total hydraulic resistance including $K_{ox}$ |
| UAE | Whole organ or segment | All sound-producing tissues | Conflates xylem embolism with cavitation in non-conductive tissues |
| AI | Whole segment | All conductive pathway | Measures total resistance including artificial gas source |

**Table S4 Dimension 4: Hydraulic weighting function**

| Method | Weighting function | Conduit-size bias | Implication for comparison |
| --- | --- | --- | --- |
| OV | Pixel count (binary; each conduit weighted by its cross-sectional area ~ Radius^2^) | None inherent; threshold-dependent | Small conduits may be missed if below pixel resolution |
| μCT | Voxel presence (binary) | None if all conduits segmented | Large conduits dominate by volume but not by hydraulic weight |
| Cav | Radius^4^ (Hagen-Poiseuille) | Strongly biased toward large vessels | Small conduits contribute negligibly to bulk conductance |
| Pne | Air-volume detection | Biased toward large conduits | Small air volumes may fall below detection threshold; conflates xylem air with intercellular spaces |
| BD | Radius^4^ (Hagen-Poiseuille) | Strongly biased toward large vessels | Same as Cav but on native tissue |
| UAE | Event count (binary) | Biased toward large conduits | Large conduits produce stronger acoustic signals; small conduits may not be detected |
| AI | Radius^4^ (Hagen-Poiseuille) | Strongly biased toward large vessels | Small conduits contribute negligibly to bulk conductance |

**Table S5 Dimension 5: Sample preparation**

| Method | Sample state | Preparation requirement | Implication for comparison |
| --- | --- | --- | --- |
| OV | *In situ* or excised, hydrated | Minimal; non-destructive | Preserves native anatomy but vulnerable to cutting artifacts |
| μCT | Excised (dehydrated/frozen) or *in vivo* | **Critical-point drying or freezing for excised; minimal for *in vivo*** | Excised preparation introduces shrinkage and tissue distortion; *in vivo* limited by radiation damage risk (Petruzzellis *et al.*, 2018) |
| Cav | Excised, debarked, centrifuged | Debarking, segment cutting | Removes bark, phloem, and cambium; alters radial pathways |
| Pne | Excised | Clamp connection to vacuum line; airtight seal | May damage tissue at connection |
| BD | Excised, rehydrated | Rehydration under pressure | May refill native embolism, altering vulnerability |
| UAE | Excised or *in situ* | Acoustic coupling | Requires acoustic sensor attachment; may introduce mechanical artifacts |
| AI | Excised, rehydrated | Gas injection under pressure; artificial gas source | May introduce artificial gas source; alters vulnerability |

**Table S6 Dimension 6: Suitability for water-mass-balance testing**

| Method | *In-vivo* capability | Time-series output | Non-destructive | Throughput | Stage-fidelity score | Rationale |
| --- | --- | --- | --- | --- | --- | --- |
| OV | ✅ Yes | ✅ Continuous | ✅ Yes | ✅ High | 5/5 | Ideal: captures dynamic embolism-physiology coupling in living plants; time-series data enable stage-I/II identification |
| μCT | ✅ Yes, but constrained | ⚠️ Limited (minutes to hours per scan) | ⚠️ Partial (cumulative radiation damage) | ❌ Low | 1/5 | Capable of *in vivo* dynamic imaging (Brodersen *et al.*, 2010; Choat *et al.*, 2015) and short-term repeated scans (≤24 h), but radiation-dose constraints (Petruzzellis *et al.*, 2018), limited temporal throughput, and lack of field portability restrict it to short-duration snapshots; unsuitable for continuous, days-long drought trajectories required for stage-fidelity prediction. |
| Cav | ❌ No (excised) | ❌ Stepwise | ❌ No | ⚠️ Medium | 1/5 | Static *ex vivo* measurement; no temporal or physiological context |
| Pne | ⚠️ Partial (excised) | ⚠️ Repeated discrete | ⚠️ Partial | ✅ High | 2/5 | Real-time but excised; gas-discharge artifacts confound embolism signal |
| BD | ❌ No (excised) | ❌ Stepwise | ❌ No | ❌ Low | 1/5 | Gold standard for *ex vivo* conductance but completely unsuitable for living-plant prediction |
| UAE | ✅ Yes | ✅Continuous | ✅ Yes | ✅ High | 3/5 | Dynamic, non-destructive event detection, but provides acoustic event counts rather than embolism percentage, cannot detect refilling, and lacks spatial localisation |
| AI | ❌ No (excised) | ❌ Stepwise | ❌ No | ❌ Low | 1/5 | Static *ex vivo* measurement; artificial gas source; no temporal or physiological context |

**Table S7 Summary statistics for Cross-method comparison.**

| Parameter | n | Median \|Δ\| | Range \|Δ\| |
| --- | --- | --- | --- |
| $\Psi_{12}$ | 27 | 0.62 MPa | 0.02–2.28 MPa |
| $\Psi_{50}$ | 68 | 0.54 MPa | 0.00–2.60 MPa |
| $\Psi_{88}$ | 44 | 0.72 MPa | 0.02–4.90 MPa |
| *S*_app_ | 27 | 18.8 % MPa^-1^ | 0.0–227.7 % MPa^-1^ |

 $S_{\text{app}}=76\%/\mid\Psi_{88}-\Psi_{12}\mid$ . Range is for absolute differences. $S_{\mathrm{app}}$ was used when slope or Weibull $c$ was not directly reported. Because $\Psi$ and slope have different units, slope divergence was not compared directly with $\Psi_{50}$ divergence. Instead, relative divergence was calculated as $Rel\Delta X=\mid\Delta X\mid/\mid X_{\mathrm{mean}}\mid$, where $X_{\mathrm{mean}}=(X_{A}+X_{B})/2$. Using this metric, slope relative divergence exceeded $\Psi_{50}$ relative divergence in 18/27 records (66.7%, median $Rel\Delta S_{\mathrm{app}}=$ 28.82%, median $Rel\Delta\Psi_{50}=$ 11.82%).

**Table S8 Summary statistics for OV-specific comparisons.**

| Parameter | n | Mean Δ | Median Δ | Median \|Δ\| | Range Δ |
| --- | --- | --- | --- | --- | --- |
| $\Psi_{12}$ | 21 | −0.01 MPa | +0.14 MPa | 0.68 MPa | −2.28 $\to$ +1.43 MPa |
| $\Psi_{50}$ | 21 | +0.31 MPa | +0.39 MPa | 0.50 MPa | −1.67 $\to$ +1.94 MPa |
| $\Psi_{88}$ | 21 | +0.69 MPa | +0.62 MPa | 0.74 MPa | −1.25 $\to$ +2.15 MPa |
| *S*_app_ | 21 | +24.54 % MPa^-1^ | +8.79 % MPa^-1^ | 20.71 % MPa^-1^ | −34.82 $\to$ +227.75 % MPa^-1^ |

$\Delta$ = OV − reference. Positive $\Delta$ means OV is less negative (more vulnerable / earlier detection). Signed differences: Mean signed $\Delta$(OV − reference) was −0.01 MPa for $\Psi_{12}$, +0.31 MPa for $\Psi_{50}$, and +0.69 MPa for $\Psi_{88}$, with positive means at the latter two thresholds but substantial variation among records. $\Psi_{12}$ direction is inconsistent: OV $\Psi_{12}$ was delayed (more negative, away from 0) in 10/21 records (47.6%) and advanced (less negative, toward 0) in 11/21 records (52.4%). The direction varies with study, species, organ, anatomical context and reference method. $\Psi_{50}$ convergence is not universal: The original studies reported significant $\Psi_{50}$ divergence in only 9/21 records (42.9%). The remaining 12 records (57.1%) showed non-significant $\Psi_{50}$ divergence — this is the “apparent convergence” zone. $\Psi_{88}$shows the most consistent bias: 17/21 records (81.0%) show OV $\Psi_{88}$ less negative (more vulnerable) than reference. Based on relative divergence, slope divergence exceeded $\Psi_{50}$ divergence in 14/21 records (66.7%) (Wilcoxon signed-rank test, P = 0.0502). $\Psi_{50}$ convergence does not imply curve shape equivalence: Among 12 records where the original studies reported no significant $\Psi_{50}$ divergence, 11 (91.7%) showed relative slope divergence greater than relative $\Psi_{50}$ divergence. Note that in the original Guan et al. (2021), the authors reported no statistically significant differences in $\Psi_{12}$, $\Psi_{50}$, or $\Psi_{88}$ for any of the five species; however, using our relative slope divergence criterion, *Prunus avium* still shows greater relative slope divergence (18.5%) than relative $\Psi_{50}$ divergence (15.6%).

**Table S9 Summary statistics for cross-method and OV-specific comparisons.**

| Feature | Cross-method comparison | OV-specific comparisons |
| --- | --- | --- |
| n $\Psi_{50}$ | 68 | 21 |
| n ($\Psi_{12}$/$\Psi_{88}$/*S*_app_) | 27 / 44 / 27 | 21 / 21 / 21 |
| Median \|${\Delta\Psi}_{50}$\| | 0.54 MPa | 0.50 MPa |
| Median \|Δ$\Psi_{12}$\| | 0.62 MPa | 0.68 MPa |
| Median \|${\Delta\Psi}_{88}$\| | 0.72 MPa | 0.74 MPa |
| Relative slope divergence > relative $\Psi_{50}$ | 66.70% (18/27) | 66.70% (14/21) |
| Median absolute divergence | $\Psi_{50}$< $\Psi_{12}$ < $\Psi_{88}$ | $\Psi_{50}$(0.50) < $\Psi_{12}$(0.68) =$\Psi_{88}$(0.74) |

**Table S10 Age-specific method differences in *Quercus douglasii* (ring-porous; data from Pratt *et al*., 2019).**

| Method pair | Age | $\mid\Delta\Psi_{10}\mid$ | $\mid\Delta\Psi_{50}\mid$ | $\mid\Delta\Psi_{75}\mid$ |
| --- | --- | --- | --- | --- |
| OV − Hydraulic | 1-year | 0.67 | 2.38 | 1.62 |
|  | 2-year | 1.20 | 0.70 | 0.38 |
|  | 3-year | 0.39 | 1.35 | 1.76 |
|  | Mean | 0.75 | 1.48 | 1.25 |
| OV − μCT | 1-year | 1.86 | 0.86 | 1.75 |
|  | 2-year | 1.40 | 0.63 | 3.28 |
|  | 3-year | 0.03 | 0.13 | 0.56 |
|  | Mean | 1.10 | 0.54 | 1.86 |
| Hydraulic − μCT | 1-year | 2.53 | 3.24 | 3.37 |
|  | 2-year | 0.20 | 1.33 | 3.66 |
|  | 3-year | 0.42 | 1.48 | 2.32 |
|  | Mean | 1.05 | 2.02 | 3.12 |

Pratt *et al.* (2020) reported method comparisons for 1-, 2-, and 3-year-old stems of *Quercus douglasii* (ring-porous). Using the age-specific data (Table S10), the “midpoint minimum, endpoint maximum” pattern is not consistently recovered. For OV − μCT, the pattern holds ($\mid\Delta\Psi_{50}\mid$ = 0.54 MPa <  $\mid\Delta\Psi_{10}\mid$= 1.10 MPa <  $\mid\Delta\Psi_{75}\mid$ = 1.86 MPa). For hydraulic − μCT, $\mid\Delta\Psi_{75}\mid$ is largest (3.12 MPa) but $\mid\Delta\Psi_{50}\mid$(2.02 MPa) is not the smallest. For OV − hydraulic, $\mid\Delta\Psi_{50}\mid$(1.48 MPa) exceeds both $\mid\Delta\Psi_{10}\mid$ (0.75 MPa) and $\mid\Delta\Psi_{75}\mid$ (1.25 MPa).  These age-specific records are not independent of the method-average rows used in the main analysis, and they illustrate that anatomy can alter the bias pattern. We therefore did not include them in the main dataset. More importantly, these results indicate that method-comparison outcomes in ring-porous species should be interpreted with caution: $\Psi_{50}$ convergence in these species cannot be assumed to indicate method equivalence, and the geometric argument is best supported in diffuse-porous species. Importantly, although the geometric midpoint pattern is not consistently recovered in ring-porous species, the statistical indistinguishability argument (Section 3) remains valid regardless: whenever the$\Psi_{50}$ confidence intervals of two methods overlap, the reported “agreement” is statistically unfalsifiable, independent of whether the two bias functions satisfy the geometric conditions for a mid-range intersection.
